# TGFB Signalling Controls Murine Renal Patterning and Nephrogenesis Via Cell Adhesion Molecule 1

**DOI:** 10.64898/2026.12.14.772600

**Authors:** Sara Qubisi, Mihai G. Dumbrava, Katryna Stronks, Christopher J. Rowan, Jasmine Bhatti, Robert D’Cruz, Rukhsar Sultana, Norman D. Rosenblum

**Author notes:** Disclosure: The authors declare no competing or financial interests. Funding: Canadian Institutes of Health Research (GSD-152379).

## Abstract

Nephron formation requires coordinated signaling between stromal cells and nephron progenitors to regulate the mesenchymal to epithelial transition (MET) by which nephrogenic precursor cells epithelialize and differentiate. Previously, we demonstrated that stromal Hedgehog–GLI signaling promotes nephrogenesis through TGFB Receptor 2 (TGFBR2)-dependent mechanisms that regulate nephrogenic MET. However, the downstream effectors linking TGFB signaling to epithelial differentiation remained unknown. Here, we identify Cell Adhesion Molecule 1 (CADM1), a member of the immunoglobulin CAM (IgCAM) family as a novel downstream target of TGFBR2 during kidney development. Bulk and single cell RNA sequencing of embryonic mouse kidneys with *Tgfbr2* deficiency in both *Foxd1^+^* and *Six2^+^* cells (*Tgfbr2*-deficient) revealed a significant downregulation of *Cadm1*. TGFBR2-mediated regulation of CADM1 was further supported by the presence of conserved SMAD2/3-binding sites within the *Cadm1* locus, a dose-dependent increase in CADM1 protein expression in response to TGFb1, and co-immunoprecipitation of CADM1 with TGFBR2 in HEK-293T cells *in vitro*. While lineage-specific deletion of *Cadm1* alone did not disrupt nephrogenesis, deletion of both *Cadm1* and *Tgfbr2* in either *Foxd1^+^* stromal cells, *Six2^+^* nephron progenitors, or in both these cell lineages abrogated nephron formation in a manner more severe than that observed with deficiency of *Tgfbr2* alone. RNA sequencing of *Tgfbr2* deficient mouse kidney tissue also demonstrated decreased expression of Neural Cell Adhesion Molecule (NCAM), a member of the CAM family and a marker of nephrogenic MET. In HEK-293T cells, NCAM co-immunoprecipitated with CADM1 and siRNA-mediated CADM1 deficiency decreased expression of NCAM. Together, these findings identify a TGFBR2–CADM1–NCAM molecular network that links stromal signaling to MET and nephron formation and establish cell adhesion regulation as a key downstream mechanism by which TGFB signaling controls nephrogenesis.

## Introduction

The mammalian kidney consists of hundreds of thousands of nephrons. Both the integrity of individual nephrons and the total number of nephrons generated is critical to kidney health and disease. Reduced nephron endowment at birth is highly associated with an increased incidence chronic kidney disease and progressive renal dysfunction later in life (Charlton, Baldelomar, Hyatt, & Bennett, 2021; Chevalier, 2023; Murugapoopathy & Gupta, 2020). Moreover, defective nephrogenesis is a central feature of Congenital Anomalies of the Kidney and Urinary Tract (CAKUT), which are the major cause of childhood chronic kidney disease (CKD) and an antecedent cause of adult-onset cardiorenal dysfunction (Nicolaou, Renkema, Bongers, Giles, & Knoers, 2015; Vivante & Hildebrandt, 2016). The lack of translational approaches that can target nephron formation, both qualitatively and quantitatively, underscores the urgent need for a deeper understanding of the mechanisms driving nephrogenesis (Hildebrandt, 2010; Kohl, Habbig, Weber, & Liebau, 2021; Kolvenbach, Shril, & Hildebrandt, 2023).

Mammalian nephrogenesis relies on a tightly regulated sequence of developmental events in which metanephric mesenchyme nephron progenitor cells (NPCs) are induced to undergo a mesenchymal to epithelial transition (MET) and subsequently differentiate into highly specialized nephron epithelia (O’Brien & McMahon, 2014; Oxburgh, 2018; Vidal et al., 2020). Derived from *Osr1⁺* intermediate mesoderm, nephron progenitor cells, marked by expression of SIX2, comprise a self-renewing source of cells competent for nephron formation (Hendry, Rumballe, Moritz, & Little, 2011; Little & McMahon, 2012). Initiated by ureteric bud-derived WNT9b, NPC MET is characterized by formation, in sequence, a of pretubular aggregates (PTAs), renal vesicles (RVs) and comma- and S-shaped bodies (CSB/SSB) that mature into segmented nephrons (Krause, Rak-Raszewska, Pietilä, Quaggin, & Vainio, 2015; O’Brien & McMahon, 2014; Vidal et al., 2020). During these morphogenetic stages, NPCs loose expression of mesenchymal markers including vimentin and gain expression of epithelial cell adhesion molecules including cadherins (Gallegos, Martovetsky, Kouznetsova, Bush, & Nigám, 2012; Hohenstein, Pritchard-Jones, & Charlton, 2015). Precise temporal regulation of MET within SIX2^+^ NPCs is essential for nephrogenesis, as disruption of cap mesenchyme maintenance or MET impairs nephron formation, arrests nephrogenesis at transitional stages, and contributes to CAKUT by compromising both nephron development and collecting system architecture (Hendry et al., 2011; Little & McMahon, 2012; Oxburgh, 2018; Rowan et al., 2018).

An expanding body of evidence indicates that *Osr1^+^* cell-derived *Foxd1^+^* cortical stromal progenitors regulate nephrogenesis by positively regulating NPC MET. *Foxd1^+^* stromal cells are initially identifiable at the periphery of the metanephric mesenchyme from where they form the kidney capsule and then the cortical stromal compartment between ureteric tips and cap mesenchyme (Krause et al., 2015; Little & McMahon, 2012; Rowan et al., 2018). Our recent studies (Rowan et al., 2018) demonstrate that Hedgehog (Hh)-GLI3 signaling in *FoxD1*+ stromal cells controls nephron formation in a non-cell autonomous manner. Cre-medicated deficiency of *Smo*, a cell surface Hh pathway effector, in *Foxd1+* stromal cells decreases nephron number by impairing formation of RVs and RV-derived mature nephrons despite an expansion of SIX2^+^ NPCs. RNA sequencing in *Smo*-deficient kidney tissue identified Transforming Growth Factor beta 2 (*Tgfb2)* as a downstream target of Hh signaling. Genetic deficiency of *Tgfb* receptor 2 (*Tgfbr2*) in both *Foxd1^+^* and *Six2^+^* cells caused nephron deficiency and preceding expansion of *Six2+* progenitors, to a degree that mimics that observed in mice with *Smo* deficiency in *Foxd1+* cells. (Rowan et al., 2018). Together, these findings support a model in which the Hedgehog–GLI3 signaling axis in *Foxd1^+^* stroma cells sustains a TGFB-dependent niche that non–cell-autonomously coordinates nephron progenitor maintenance and differentiation via MET (Rowan et al., 2018).

The downstream molecular effectors by which stromal TGFβ signaling governs progenitor cell differentiation and nephron assembly remain undefined (Rowan et al., 2018). Here, we identify TGFB-dependent mechanisms that control the *Foxd1^+^* stromal–NPC signaling axis and regulate nephrogenesis and nephron number. Using RNA sequencing and compound mutant mice deficient in *Tgfbr2* in both *Foxd1^+^* and *Six2^+^* cells, we identify *Cadm1*, a member of the immunoglobulin cell adhesion molecule (IgCAM) family as a downstream *Tgfbr2* target. Analysis of kidney morphogenesis in mice with cell lineage-specific deficiency of *Cadm1* did not reveal a requirement for *Cadm1.* In contrast, deficiency of both *Cadm1* and *Tgfbr2* in either *Foxd1^+^*, *Six2^+^*, or both the *Foxd1^+^* and *Six2^+^* cell lineages disrupted kidney morphogenesis to an extent far greater than previously described for deficiency of *Tgfbr2* alone. The expression of NCAM, a second member of the CAM family, was also decreased in compound mutant mice deficient in *Tgfbr2* in both *Foxd1^+^* and *Six2^+^* cells. Moreover, NCAM expression is dependent on expression of CADM1 and NCAM associates with CADM1 in vitro. Together, these findings support our model proposing that TGFBR2-dependent signaling engages CADM1 which functions with TGFBR2 to regulate stromal patterning and MET during nephrogenesis.

## Methods and Materials

### Ethics statement

All animal experiments were reviewed and approved by the Animal Ethics Committee at the Hospital for Sick Children (SickKids) and conducted in accordance with the guidelines established by the Canadian Council on Animal Care. All experimental procedures involving animals were carried out at The Centre for Phenogenomics (TCP, Toronto, Canada) under institutionally approved animal use protocols.

### Mouse models

To generate conditional mutants, floxed alleles for *Cadm1* and *Tgfbr2* were combined with cell type specific Cre drivers to achieve targeted gene deletion in *Foxd1^+^* stromal cells and/or *Six2^+^* nephron progenitors. The principal experimental genotypes therefore included: *Foxd1Cre;Cadm1^fl/fl^*, *Six2Cre;Cadm1^fl/fl^, Foxd1Cre;Six2Cre;Cadm1^fl/fl^*, *Foxd1Cre;Tgfbr2 ^fl/fl^*,*Cadm1^fl/fl^*, *Six2Cre;Tgfbr2 ^fl/fl^*,*Cadm1^fl/fl^*, and *Foxd1Cre;Six2Cre;Tgfbr2 ^fl/fl^*,*Cadm1^fl/fl^*, together with the appropriate control cohorts *Tgfbr2 ^fl/fl^* and/or *Cadm1^fl/fl^*.

For stromal-specific deletions, *Foxd1Cre-eGFP* males were crossed with *Cadm1^fl/fl^* or *Tgfbr2 ^fl/fl^* and/or *Cadm1^fl/fl^* females. Specific nephron progenitor mutants were produced by breeding *Six2Cre-eGFP* males with the same floxed females. Compound mutants were generated by sequentially intercrossing *Foxd1Cre* and *Six2Cre* lines carrying the floxed alleles and then mating resulting compound males to floxed females to amplify the desired genotypes.

All breeders, offspring, and harvested kidneys were genotyped by PCR using gene-specific primers (*Supplementary Table S1*). Deletion of the target genes in the intended cell populations was validated by PCR analysis.

### HEK 293T cell culture, maintenance, and transfection

HEK 293T cells were maintained in complete media of Dulbecco’s Modified Eagle Medium DMEM/F-12, HEPES-(Gibco™-Cat# 11330057) supplemented with 10% fetal bovine serum (Gibco™-Cat# A5209502) and 1% penicillin-streptomycin (Gibco™-Cat# 15140122). Cells were cultured at 37 °C in a humidified incubator with 5% CO₂. For routine maintenance, cells were passaged at 70–80% confluence. Culture medium was removed, and cells were rinsed with DPBS, no calcium, no magnesium (Gibco™-Cat#14190144) before detachment using 0.05% trypsin-EDTA (Gibco™-Cat# 25200056). Detached cells were resuspended in fresh complete medium and seeded at the desired density in new culture plates. Cells were regularly monitored for morphology and confluence, and only low-passage cells were used for experiments.

For siRNA-mediated knockdown of *CADM1* and *TGFBR2*, HEK293T cells were seeded onto 12-well plates containing coated glass coverslips and allowed to adhere overnight. Control siRNA and siRNA targeting *CADM1* (Invitrogen™-Assay ID s24327-Exon4) and *TGFBR2* (Invitrogen™-Assay ID: s14077-exon 4) were purchased from Invitrogen. Cells were transfected with siRNA using Lipofectamine™ 3000 Transfection Reagent (Invitrogen™-Cat#L3000015) according to the manufacturer’s instructions. Following transfection, cells were either processed for downstream assays or incubated in fresh complete medium until subsequent analysis. Control and knockdown target mRNA transcripts by siRNA was validated using qPCR using exon specific primers (Supplementary Table S2)

### Bulk RNA sequencing and analysis

E13.5 kidneys from *Foxd1Cre;Six2Cre;Tgfbr2* mutant embryos and corresponding controls (Supplementary Table S3) were dissected and immediately stored in RNAlater® (Sigma-Aldrich™-Cat#R0901). Two kidneys were pooled per biological replicate, with four biological replicates per genotype across four separate litters. Total RNA was extracted using the RNeasy Mini Kit (Qiagen™-Cat#74104). RNA quality and quantity were assessed using an Agilent RNA 6000 Pico Lab Chip, and all samples had RIN values >9.4. Bulk RNA sequencing was performed using paired-end, stranded mRNA libraries prepared with the NEBNext® Ultra™ II Directional RNA Library Prep Kit for Illumina® (New England Biolabs™-Cat#7490) and sequenced using standard Illumina platforms. Reads were aligned to the mouse reference genome (mm10/m38.p5) with GENCODE M16 gene annotations. Raw FASTQ reads were quality-checked using FastQC (v0.11.5) and processed with Trim Galore (v0.5.0; Cutadapt v1.10) for adapter removal and quality filtering (Phred score ≥25, 5ʹ end clipping of 6 bp, minimum length 40 bp). Post-trimming quality was reassessed using FastQC. rRNA and mitochondrial RNA contamination were evaluated using FastQ-Screen (v0.10.0), and read distribution, duplication rates, and strandedness were assessed using RSeQC (v2.6.2). Trimmed reads were aligned to the reference genome using STAR (v2.6.0c), and gene-level counts were generated using HTSeq-count (v0.6.1p2) in intersection_non empty mode, retaining uniquely mapped reads and excluding multi-mappers. Differential gene expression analysis was performed using DESeq2 (v1.26.0) and edgeR (v3.28.1) in R (v3.6.1). DESeq2 included low-count filtering (≥10 reads), independent filtering, and rlog transformation for visualization (PCA, heatmaps, MDS). edgeR used TMM normalization and GLM quasi-likelihood testing, with covariates included where applicable. Differentially expressed genes were defined using FDR ≤0.05 with log2 fold change thresholds of ±0.585 to ±1, with additional filtering based on expression consistency across replicates and caution applied to low-expression genes (FPKM <2–3). All results were compiled in sequencing reports containing QC metrics, alignment statistics, and gene-level expression and differential expression outputs. Raw sequencing data and gene-level count tables have been deposited in NCBI GEO under accession GSE359476.

### scRNA sequencing and analysis

Embryonic kidneys from control and *Foxd1Cre;Six2Cre;Tgfbr2* mutant mice at E13.5 were dissociated into single-cell suspensions and processed for library preparation using the 10x Genomics 10x Genomics Chromium Single Cell 3ʹ Reagent Kit v3 according to the manufacturer’s protocols. One library was generated per genotype (one control and one mutant; Supplementary Table S3). Libraries were sequenced paired-end on an Illumina NextSeq 500. Sequencing quality metrics were assessed using RNA-SeQC (v1.1.7), and all samples met quality control criteria for downstream analyses. Raw FASTQ files were aligned to the mouse reference genome (mm10) using STAR aligner (v2.5.2b), which performs simultaneous genome and transcriptome alignment to improve transcript assignment accuracy. Alignment processing incorporated SAMTOOLS (v1.3.1) and BEDTOOLS (v2.26.0). Gene–barcode matrices were generated using the CELLRANGER pipeline (v3.0.2), and filtered matrices containing high-confidence cellular barcodes were used for subsequent analyses. Downstream computational analyses were performed in R (v3.5.1) using SCATER (v1.2.0), SCRAN (v1.2.2), SEURAT (v2.2.0), SC3 (v1.3.14), RTSNE (v0.11), EDGER (v3.16.5), CELLRANGERRKIT (v1.1.0), and PCAMETHODS (v1.50.0). Low-quality cells and lowly expressed genes were excluded prior to normalization and scaling. Dimensionality reduction was performed using principal component analysis (PCA) followed by t-distributed stochastic neighbor embedding (t-SNE). Unsupervised clustering and differential gene expression analyses were used to identify cell type–specific transcriptional changes between mutant and control kidneys, and cellular populations were annotated based on established marker genes associated with nephrogenesis and kidney development. Raw sequencing data and processed gene barcode matrices have been deposited in NCBI GEO under accession GSE359475.

### Tissue fixation and histology

Pregnant female mice were euthanized by carbon dioxide inhalation. Embryonic day 0.5 (E 0.5) was designated as midday on the day a vaginal plug was observed. Embryonic kidneys were collected and fixed in 4% paraformaldehyde (PFA) at 4°C overnight. Samples were subsequently transferred to 70% ethanol and processed for paraffin embedding and sectioning. Tissue processing, paraffin sectioning, and Hematoxylin and Eosin (H&E) staining were carried out by the CMHD Core Pathology Laboratory at The Centre for Phenogenomics (TCP), Toronto, Canada.

### Immunofluorescence staining

Immunostaining was performed on paraffin-embedded, PFA-fixed kidney sections (5 μm). Sections were deparaffinized in xylene, rehydrated through graded ethanol, and subjected to antigen retrieval in sodium citrate buffer (pH 6.0) using a microwave pressure cooker. Sections were blocked in DAKO Protein Block Serum-Free (Agilent Technologies), then primary antibodies (Supplementary Table S4) were applied overnight at 4 °C, followed by PBS washes and incubation with secondary antibodies (Supplementary Table S3). Slides were mounted with DAKO Fluorescence Mounting Medium (Agilent Technologies) and imaged using Zeiss epifluorescence microscope. For each kidney, a minimum of three sections from at least three biological replicates were analyzed.

For HEK-293T cells were seeded onto 12-well plates containing coated glass coverslips and allowed to adhere overnight. Cells were then washed with phosphate-buffered saline (PBS) and fixed with 4% paraformaldehyde (PFA) for 15 minutes at room temperature. Following fixation, cells were permeabilized with 0.1% Triton X-100 in PBS for 10 minutes and blocked in DAKO Protein Block Serum-Free (Agilent Technologies) for 1 hour at room temperature. Primary antibodies (Supplementary Table S4) were applied and incubated overnight at 4 °C. After three washes with PBS, cells were incubated with the corresponding fluorescently labeled secondary antibodies for 1 hour at room temperature. Nuclei were counterstained with DAPI, and coverslips were mounted onto glass slides DAKO Fluorescence Mounting Medium (Agilent Technologies). Fluorescence images were acquired using a Zeiss epifluorescence microscope.

### Quantification and proliferative index of *Six2^+^* nephron progenitor cells

After immunostaining, *Six2^+^* nephron progenitor cells were quantified. For each kidney, three to five representative fields were analyzed, with two kidneys examined per animal (n =3 - 6 per group for controls and mutants). Results were demonstrated as the number of *Six2^+^* cells per ureteric bud tip.

### Quantification of nephron (glomeruli) number

E18.5 control and mutant embryonic kidneys were fixed, paraffin embedded, and sectioned sagittally. Glomerular counts and kidney volume were determined following established protocols (Bertram, Soosaipillai, Ricardo, & Ryan, 1992; Cain et al., 2009). For nephron quantification, sections were stained with Periodic Acid–Schiff (PAS), and the total number of glomeruli identified across all sections of each kidney was used to estimate nephron endowment per kidney. Kidney volume was determined by measuring the cross-sectional area of each section using AxioVision 4.6.3-SP1 (Zeiss), multiplying the measured area by the section thickness (100 μm), and summing the resulting volumes across all sections to calculate the total kidney volume.

### Kidney-to-body weight ratio analysis

At embryonic day 18.5 (E18.5), control and mutant embryos were collected, and body weight was recorded immediately after dissection. Embryonic kidneys were dissected in fixed in 4% PFA overnight followed by 70% ethanol for another 24 hours and weighed individually on a precision balance. The kidney to body weight ratio was calculated by dividing the combined weight of both kidneys by the total body weight of the embryo. Ratios were determined for each embryo and compared between control and mutant groups.

### Quantification of nephron intermediate structures

E18.5 kidneys from control and mutant embryos were collected, fixed, and sectioned at 5 μm increments. Sections were selected starting from the midline of each kidney to ensure consistent sampling. LHX1^+^ nephron intermediate structures were identified by immunostaining. To reduce sectioning bias, equivalent sections from control and mutant kidneys were processed in parallel. At least two sections per kidney were analyzed, with 2-3 biological replicates per genotype across two independent experiments. Data are presented as the number of LHX1^+^ structures per kidney, providing an estimate of nephron intermediate populations in control and mutant kidneys.

### Quantitative PCR (qPCR)

Total mRNA was extracted from E13.5 control and mutant whole kidneys using the RNeasy Mini Kit (Qiagen™-Cat#74104). Equal amounts of RNA from each sample were reverse-transcribed into cDNA with the SuperScript™ First-Strand Synthesis System for RT-PCR (Invitrogen™-Cat# 11904018). Quantitative PCR was performed using gene specific primers (Supplementary Table S2), and expression values were normalized using the average Ct values of two housekeeping genes: B2M and GAPDH. Relative expression levels between control and mutant samples were calculated using the ΔΔCt method. For each gene, at least three biological replicates and three technical replicates were analyzed.

### Western blot and Co-Immunoprecipitation assays

Western Blot: HEK-293T cells were seeded in 10-cm plates (three plates per experimental condition) and either left untreated or treated with TGFB1 (10 nM) for 0 to 120 minutes to activate TGFB signaling. Cells were lysed, and total protein concentrations were determined using a BCA assay. Lysates were mixed with Laemmli buffer, heated at 95 °C for 5 minutes, and stored at −20 °C. For Western blot analysis, 50 μg of protein per sample was loaded onto 10% or 7.5% SDS-PAGE gels, separated, and transferred to membranes for immunodetection.

Co-Immunoprecipitation (Co-IP): For Co-IP experiments, 1200 μg of protein lysate was incubated with 5 μg of antibody targeting either TGFBR2 or CADM1, followed by precipitation with Protein G agarose beads. After washing, immune complexes were eluted in Laemmli buffer and analyzed by Western blot as described above.

### Statistical analyses

All statistical analyses were conducted using GraphPad Prism (version 9.0). Differences between group means were assessed using a two-tailed Student’s *t*-test. Statistical significance was defined as *P* ≤ 0.05. Data are presented as mean ± standard error of the mean (SEM), with error bars representing the SEM.

## Results

### *Cadm1* Is a downstream target of *Tgfbr2* during embryonic kidney development

Our published results demonstrate that simultaneous *TgfbR2* deficiency in embryonic stromal and nephrogenic progenitor cells phenocopies *Smo* deficiency in stromal cells (Rowan et al., 2018). These results provide a basis to identify transcriptional targets of TGFB receptor-mediated signaling that control NPC MET. To identify TGFBR2-regulated targets, we performed both bulk and single cell RNA (scRNASeq) sequencing on *Foxd1Cre*;*Six2Cre*;*Tgfbr2^fl/fl^* mutants at E13.5 (Figure 1A), a stage that precedes the emergence of the mutant phenotype and is informative regarding primary underlying pathogenic mechanisms. Bulk RNA sequencing was conducted on mutant and littermate control (*Tgfbr2^fl/fl^*) samples (n = 4, P < 0.01) (Fig.1A and Table S3). In total, we obtained over 15 million reads from control and mutant tissue samples and identified 229 differentially expressed genes at a statistical cut-off of p < 0.0015. Quality control analysis using principal component analysis (PCA) and sample clustering demonstrated a clear demarcation between control and mutant samples (Fig. S1). While bulk RNA Sequencing results suggested that *Tgfbr2* expression was upregulated in mutant samples (Table S5), examination of the levels of RNA transcripts corresponding to exon 4, the *Cre-LoxP* target, demonstrated a marked decrease of exon 4 RNA transcripts, a finding which is consistent with the results of PCR-based genotyping (Fig. S2). The apparent increase in *Tgfbr2* transcription in mutant mice likely reflects detection of exons 5’ to the deleted exon 4. A heatmap of the differentially expressed genes (DEGs) between control and mutant embryonic kidneys revealed pronounced downregulation of several genes critical for kidney development, including *Cited1*, *Sall3*, *Dll1*, *Eya2*, and *Meox2* (Figure 1B; Table S5). Gene ontology (GO) analysis of the downregulated DEGs revealed widespread suppression of biological processes associated with nephrogenesis, particularly those related to cellular differentiation and epithelialization including nephron segmentation and nephron epithelial development, (Fig. S3). To further identify affected biological pathways in mutant embryonic kidneys (n = 4, P < 0.05), a KEGG pathway analysis revealed a significant downregulation of cell adhesion molecules, with decreased expression of *Cadm1* and *Ncam*, both of which are members of the Cell Adhesion Molecules (CAM) family, as well as decreased expression of integrins *Itga*9 and *Itga6* (Fig. 1C).

**Figure 1.**
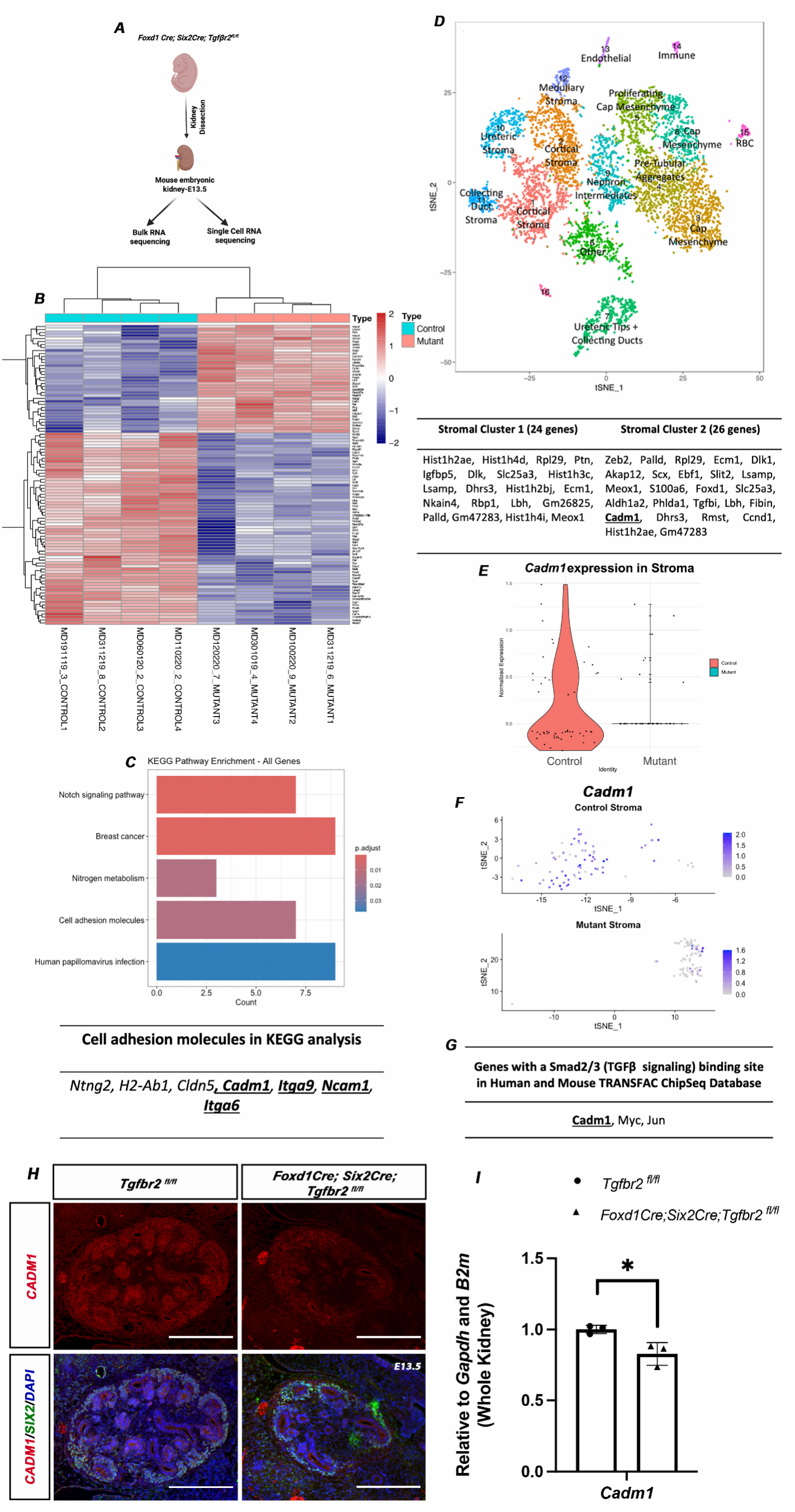
Bioinformatic analyses of RNA transcripts isolated from *Foxd1Cre;Six2Cre;Tgfbr2^fl/fl^* embryonic kidneys at E.13.5 identify *Cadm1* as a downstream target of TGFB signaling. A) Overview of the experimental design using E13.5 *Foxd1Cre;Six2Cre;Tgfbr2^fl/fl^* embryonic kidneys. B) Heatmap visualization of top 100 DEGs in *Foxd1Cre;Six2Cre;Tgfbr2^fl/fl^* kidney tissue compared to *Tgfbr2^fl/fl^* control embryonic kidney tissue (n = 4, P < 0.0015). C) KEGG enrichment analysis in *Foxd1Cre;Six2Cre;Tgfbr2^fl/fl^* mutant kidney tissue showing the most significantly downregulated pathways (P < 0.0015), including a complete list of genes within the Cell Adhesion Molecules pathway. D) tSNE plot showing 16 clusters in *Foxd1Cre;Six2Cre;Tgfbr2^fl/fl^* mutant and *Tgfbr2^fl/fl^* control E13.5 kidneys (n=3, P<0.001), with a full list of downregulated genes in two cortical stromal clusters with emphasis on *Cadm1* in stromal cells. E) Violin plot of *Cadm1* expression in the stroma of control and mutant embryonic kidneys (P<0.001). F) tSNE plot of *Cadm1* expression in stromal cells in both control and mutant embryonic kidneys (P<0.001). G) E) List of genes with *Smad2/3* binding sites shows that *Cadm1* binds to *Smad2/3*. H) Immunofluorescence staining of CADM1 in control and *Foxd1Cre;Six2Cre Tgfbr2^fl/fl^* embryonic kidney at E13.5 (n=3, Scale bar: 50 µm). I) Quantitative PCR analysis of Cadm1 expression in whole E13.5 kidney in *Foxd1Cre;Six2Cre;Tgfbr2^fl/fl^* mutant and *Tgfbr2^fl/fl^* control mice. Values represent mean ± SEM; significance assessed by unpaired Student’s t-test (*P < 0.05).

To assess whether the observed effects on gene expression were reflective of cell-specific transcriptional changes, we conducted scRNASeq of control and mutant embryonic kidney tissue isolated at E13.5. t-SNE clustering of 1257 cells from control samples and 1882 cells from mutant samples identified 16 distinct cell populations in both control and mutant samples (Fig. 1D, Fig. S4). Since deficiency of *Tgfbr2* in *FoxD1+* stromal cells, but not *Six2^+^* NPCs, causes an increase in SIX2^+^ NPCs preceding the decreased formation of RVs and mature nephrons, we analyzed gene expression within cortical stroma clusters 1 and 2 and identified *Cadm1* among the top downregulated genes. This finding was independently validated in isolated stromal cells from control and mutant mice (Fig. 1E and 1F) confirming consistency with the KEGG analysis. *Cadm1* RNA downregulation was further confirmed by qPCR (P < 0.05) of whole kidney mRNA (Fig 1I). At the protein level, immunostaining of E13.5 kidney tissue demonstrated CADM1 expression in stromal, NPC and ureteric cells in control mice and loss of CADM1 expression in stroma and NPCs in mutant embryonic kidneys (Fig. 1H). Finally, since TGFBR2 signals downstream to SMAD2/3, we performed an *in silico* analysis using the Transfac ChIP-seq database to identify Smad2/3 binding sites conserved in both mouse and human. This analysis identified Smad2/3 binding sites at the *Cadm1* locus, further suggesting that CADM1 is a direct transcriptional target of TGFβ signaling (Fig. 1G). Together, these results establish *Cadm1* as a key downstream target of *Tgfbr2*, linking TGFβ pathway activity to the regulation of cell adhesion during kidney development.

### CADM1 associates with TGFBR2, is increased by TGFB, and controls cell migration

To investigate interactions between TGFbR2 and CADM1 at the protein level, we performed a series of in vitro protein assays, including western blotting and co-immunoprecipitation in HEK-293T cells. HEK-293T cells were selected based on the high degree of conservation between human and mouse CADM1 and TGFBR2 protein sequences (CADM1, mouse vs. human 98.6% identity; TGFBR2, mouse vs. human 94.2% identity) (BlastP, 2026). First, to assess whether CADM1 is regulated by TGFB signaling, HEK-293T cells were stimulated with human recombinant TGFB1 protein (10 ng/mL) to activate TGFB signaling events. Immunofluorescence analysis of treated and untreated cultured HEK-293T cells revealed a qualitative increase in CADM1 protein expression following TGFB1 treatment, with markedly higher signal intensity observed at 120 minutes compared to baseline (0 minutes) (Fig. 2A). These findings were quantitated by western blot analysis demonstrating a time dependent increase in CADM1 expression relative to GAPDH, beginning as early as 15 minutes post administration of TGFb1 protein (Fig 2B, 2C). By 120 minutes post treatment with TGFB1, CADM1 levels were significantly increased by 197% compared to baseline (Fig. 2B and 2C). We next examined whether CADM1 physically associates with TGFBR2. Co-immunoprecipitation assays were performed by immunoprecipitating TGFBR2 from HEK-293T lysates, followed by immunoblotting for CADM1. A distinct CADM1 band at the expected molecular weight (∼110 kDa) was detected in TGFBR2 immunoprecipitates (Fig. 2D), indicating an interaction between CADM1 and TGFBR2 proteins.

**Figure 2.**
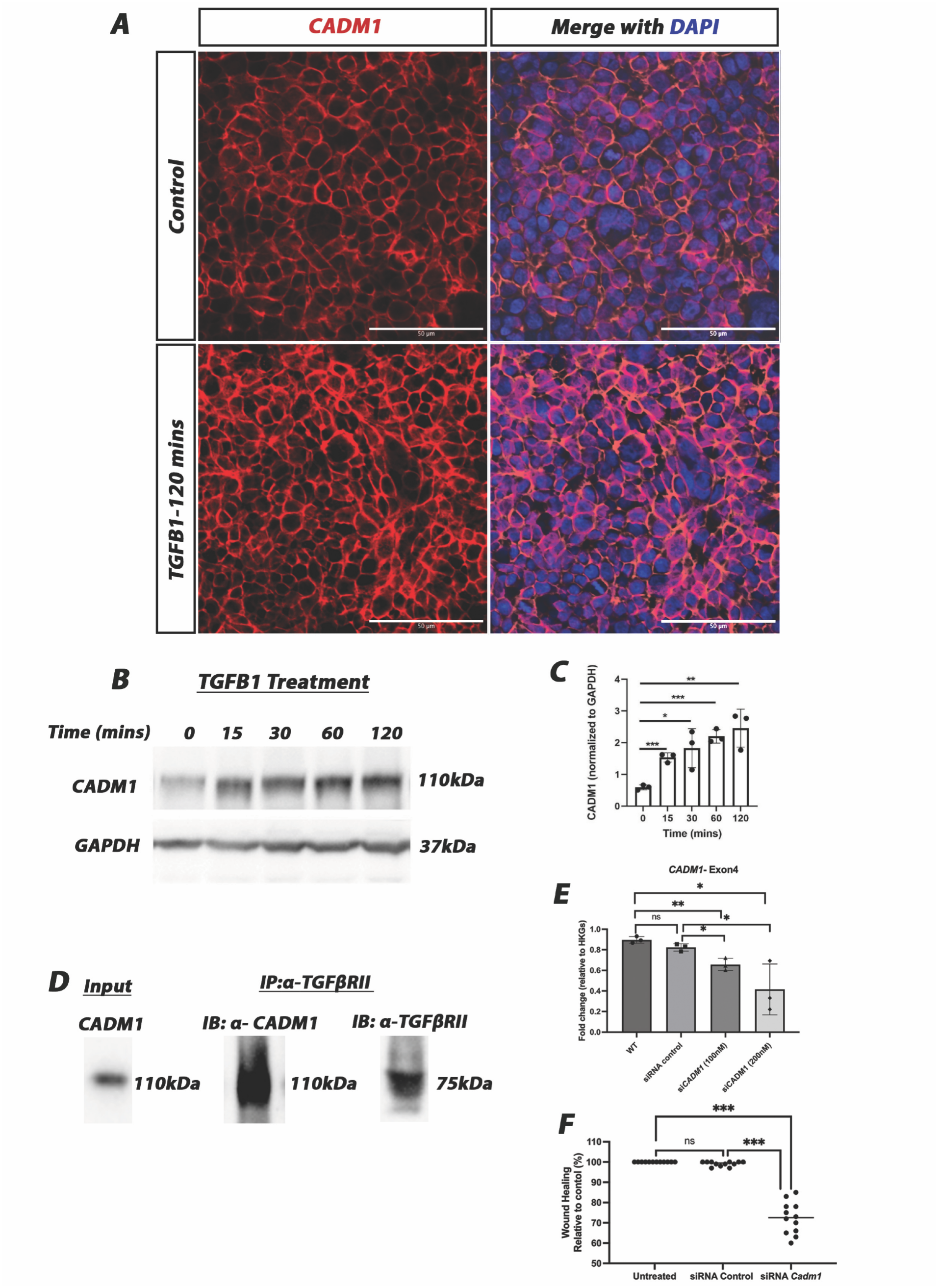
CADM1 associates with TGFBR2 and is increased by TGFB1 Signaling. A). Comparative CADM1 immunofluorescence in HEK-293T cells at 0 minutes (baseline) versus 120 minutes after TGFB1 treatment (n = 3; scale bar = 50 µm). B) Western blot analysis of CADM1 in HEK-293T cells showing that TGFB1 (10 ng/µL) treatment induces CADM1 expression in a dose-dependent manner (n = 3 biological replicates). C) Western blot quantification of CADM1 protein levels in HEK-293T cells following TGFb1 (10 ng/µL) treatment. Values represent mean ± SEM; significance assessed by unpaired Student’s t-test (n=3,*P < 0.05, ***P ≤ 0.001). D) Co-immunoprecipitation demonstrates that CADM1 and TGFBR2 interact. Immunoprecipitation of TGFBR2 protein (∼75 kDa) pulls down CADM1 (∼110 kDa,). Input controls confirm CADM1 expression (n=3). E) qPCR quantification of *CADM1* exon 4 transcript levels in HEK-293T cells following transfection with siRNA targeting the same exon (n=3,*P < 0.05, **P <0.01). F) Migratory capacity of HEK-293T cells following CADM1 knockdown, assessed by wound-healing assay over 24 h (n=6, ***P ≤ 0.001).

To begin to investigate CADM1 function, we performed *CADM1* siRNA-mediated knockdown in HEK-293T cells, targeting *CADM1* exon 4 with a. siRNA concentration (200 nM) that did not negatively affect cell viability (Fig. S5). Depletion of CADM1 by 50% (Fig. 2E), significantly reduced CADM1 expression, cell–cell adhesion, increased cell spreading and induced disorganisation of F-actin architecture (Fig. S5). In wound-healing assays, knockdown cells showed an approximately 30% reduction in migratory capacity (Fig. 2F), indicating impaired collective movement. Together with the TGFβ-dependent increase in CADM1 expression and its association with TGFBR2, these data demonstrate a functional role for *CADM1* in cell–cell adhesion and migration and support a mechanistic link between CADM1 and TGFβ signalling.

### *Cadm1* alone is dispensable for murine kidney development

Our data identify *Cadm1* as a downstream target of *Tgfbr2*-dependent signaling. Next, we investigated the functional role of *Cadm1* in kidney morphogenesis by generating mice deficient in *Cadm1*. Since nephrogenesis is dependent on interactions between *Foxd1^+^* and *Six2^+^* cells, we generated mice with *Cadm1* deficiency in either or both of these cell lineages using Cre–dependent excision directed by a *Foxd1^+^-*specific or nephron progenitor *(Six2^+^)*-specific promoter. Mutant embryonic kidneys were assessed by histology with specific attention to stromal and nephrogenic tissue elements, kidney-to-body weight ratio, and nephron number. Immunostaining for CADM1 confirmed *Cadm1* deletion from *Foxd1^+^* stroma and/or *Six2^+^* nephron progenitors (Fig 3A-3D). Histological analysis of E18.5 kidneys revealed normal nephrogenesis across all *Cadm1*-deficient mice, which were characterized by intact renal capsule formation, well-organized cortical and medullary architecture, and normal nephron structure and patterning (Fig. 3E–3H). Consistent with this histologic appearance, immunofluorescence imaging of SIX2+ cells demonstrated preservation of NPCs in control and *Cadm1* deficient kidneys in both single-lineage and compound mutants, confirming that *Cadm1* deletion did not affect the maintenance or spatial localization of nephron progenitors (n = 3; P < 0.01) (Fig. 3I–3L). Further, *Cadm1*-deficient kidneys in single or compound lineage mutants showed no significant change in the number of *SIX2⁺* nephron progenitor cells per UB tip compared with controls (Fig. 3R). Similarly, immunostaining of PBX1+ cells revealed no detectable abnormalities in cortical stromal formation following *Cadm1* deletion (n = 3; P < 0.01) (Figure 3M–3P). Consistent with normal kidney morphology, kidney weight normalized to embryonic body weight showed no significant differences across all *Cadm1*-deficient genotypes compared to controls (Figure 3Q), suggesting that kidney growth is not dependent on *Cadm1* in either stromal or nephron progenitor populations. Next, we assessed the impact of *Cadm1* deficiency on the total number of nephrons generated (Fig. 3S). Given that the *Six2Cre* transgene can itself reduce nephron endowment due to ectopic *Six3* expression in nephron progenitors (Perl et al., 2024), we included wild-type (WT) and *Six2Cre* littermates as additional controls to distinguish transgene-specific effects from *Cadm1* deletion effects. Kidneys from WT, *Cadm1^fl/fl^*, *Six2Cre*, and *Cadm1* deficient genotypes were sectioned, PAS stained, and all glomeruli across sections at 100 um intervals were counted to estimate total nephron endowment (Bertram et al., 1992; Cain et al., 2009). Consistent with prior observations in *Six2-TGC* transgenic mice (Perl et al., 2024), *Six2Cre* control kidneys exhibited a 23.4% decrease in nephron number compared to WT controls (P<0.01) and a 13% decrease compared to *Cadm1^fl/fl^* control mice (P<0.01). In contrast, nephron number did not significantly differ between WT control and *Cadm1^fl/fl^* control mice (P=0.09) (Fig 3S). Kidneys with *Cadm1* deficiency in the stromal compartment were characterized by similar nephron number compared to *Cadm1^fl/fl^* control kidneys (Fig. 3S). Similarly, mice with *Cadm1* deficiency in *Six2^+^* nephron progenitors or in both stromal and NPC compartments did not exhibit significant changes in nephron number compared to *Cadm1^fl/fl^* control kidneys and *Six2Cre* control kidneys (Fig. 3S). Together, these results indicate that *Cadm1* deficiency alone does not impair nephrogenesis and is dispensable for normal nephron endowment, nephron progenitor maintenance, and kidney growth.

**Figure 3.**
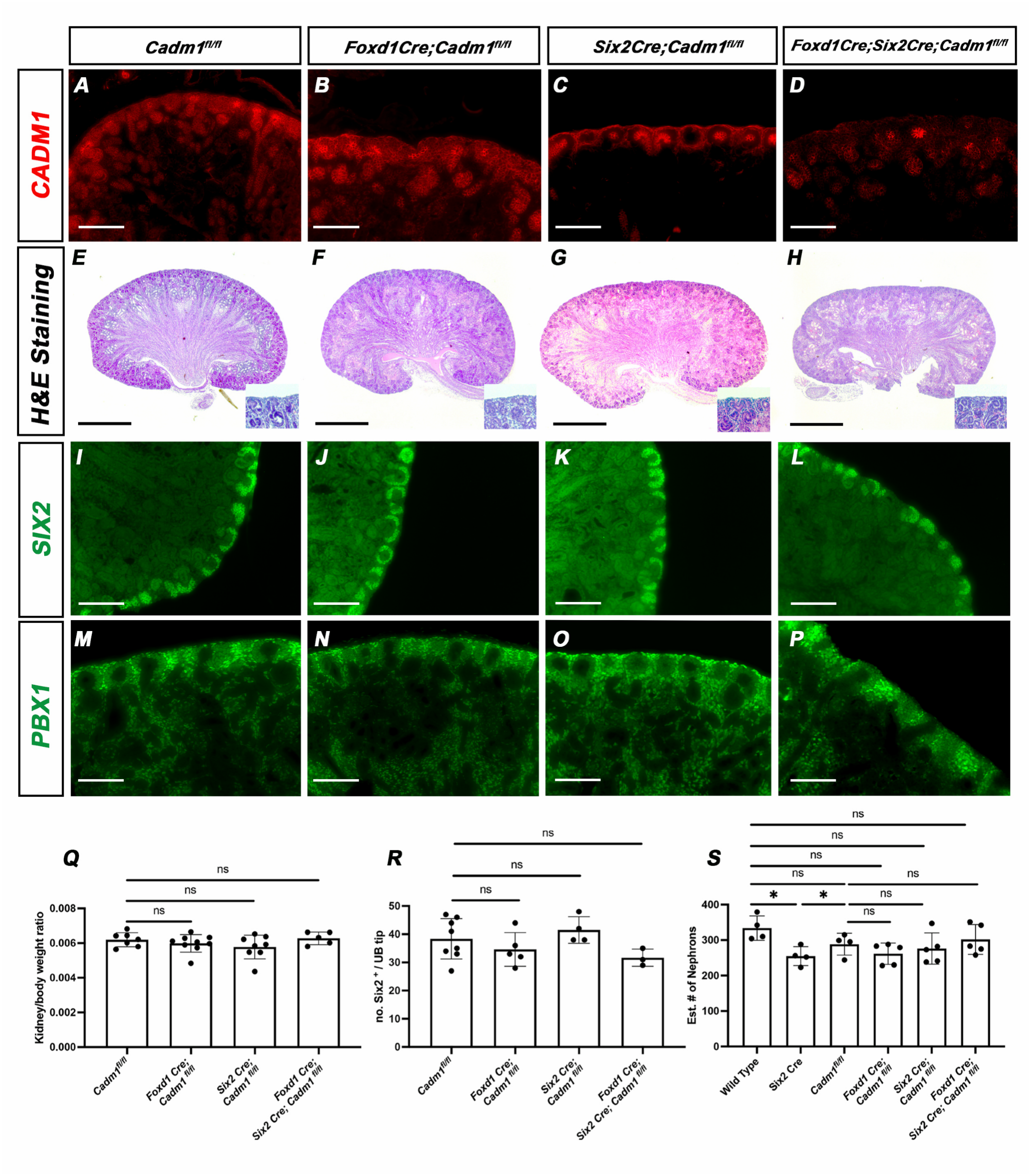
*Cadm1* deficiency alone is insufficient to disrupt murine kidney development. (A-D) CADM1 immunostaining in E18.5 embryonic kidneys confirms successful mutant genotyping, showing loss of CADM1 expression in *LoxP*-targeted tissues, including the *Foxd1^+^* stromal compartment (3A), the *Six2^+^* nephrogenic lineage (3C), and combined lineage populations (3D)(n=2-3 littermates, Scale bar= 20 µm). (E-H) H&E staining of mid-sagittal sections of E18.5 control and mutant kidneys (n=2-3 littermates). (I-L) SIX2 immunostaining marking cap mesenchyme and SIX2^+^ NPCs in control and mutant in E18.5 embryonic kidneys (n=2-3 littermates, Scale bar= 20 µm). (M-P) PBX1 immunostaining visualizing cortical stroma in control and mutant in E18.5 embryonic kidneys (n=2-3 littermates, Scale bar= 50 µm). Q) Kidney to body weight ration analysis between control and mutant kidneys. R) Quantification of SIX2^+^ NPCs per ureteric bud in control and mutants in E18.5 embryonic kidneys (n=2-3 littermates,). S) Estimated number of nephrons per controls and mutant in E18.5 embryonic kidneys groups (n=2-3 littermates). Values represent mean ± SEM; significance assessed by unpaired Student’s t-test (*P < 0.05).

### *Cadm1* regulates murine nephrogenesis in a *Tgfbr2-*dependent manner

The interactions observed between CADM1 and TGFBR2 in HEK-293T cells provide a basis to determine whether CADM1 and TGFBR2 interact *in vivo* to control renal morphogenesis. To test this possibility, we generated mice with deficiency of both *Cadm1* and *Tgfbr2* in *Six2^+^* NPCs, *Foxd1^+^* stromal cells, or in both lineages simultaneously. Consistent with our previous analysis of *Cadm1* single deletion mutants, PCR genotyping together with CADM1 immunostaining further confirmed loss of *Cadm1* in *Foxd1^+^* stromal cells (Fig. 4B), *Six2^+^* nephron progenitors (Fig. 4C), and in both cell lineages in compound mutants (Fig. 4D). The effect of *Cadm1* and *Tgfbr2* deficiency in each mouse mutant was assessed at the level of histology with specific identification and organization of SIX2^+^ and PBX1^+^ cells. Nephrogenesis was indirectly assessed by measuring the ratio of kidney to body weight and directly by measuring the number of Six2+ cells/UB tip, LHX1+ structures and maturing nephrons.

**Figure 4.**
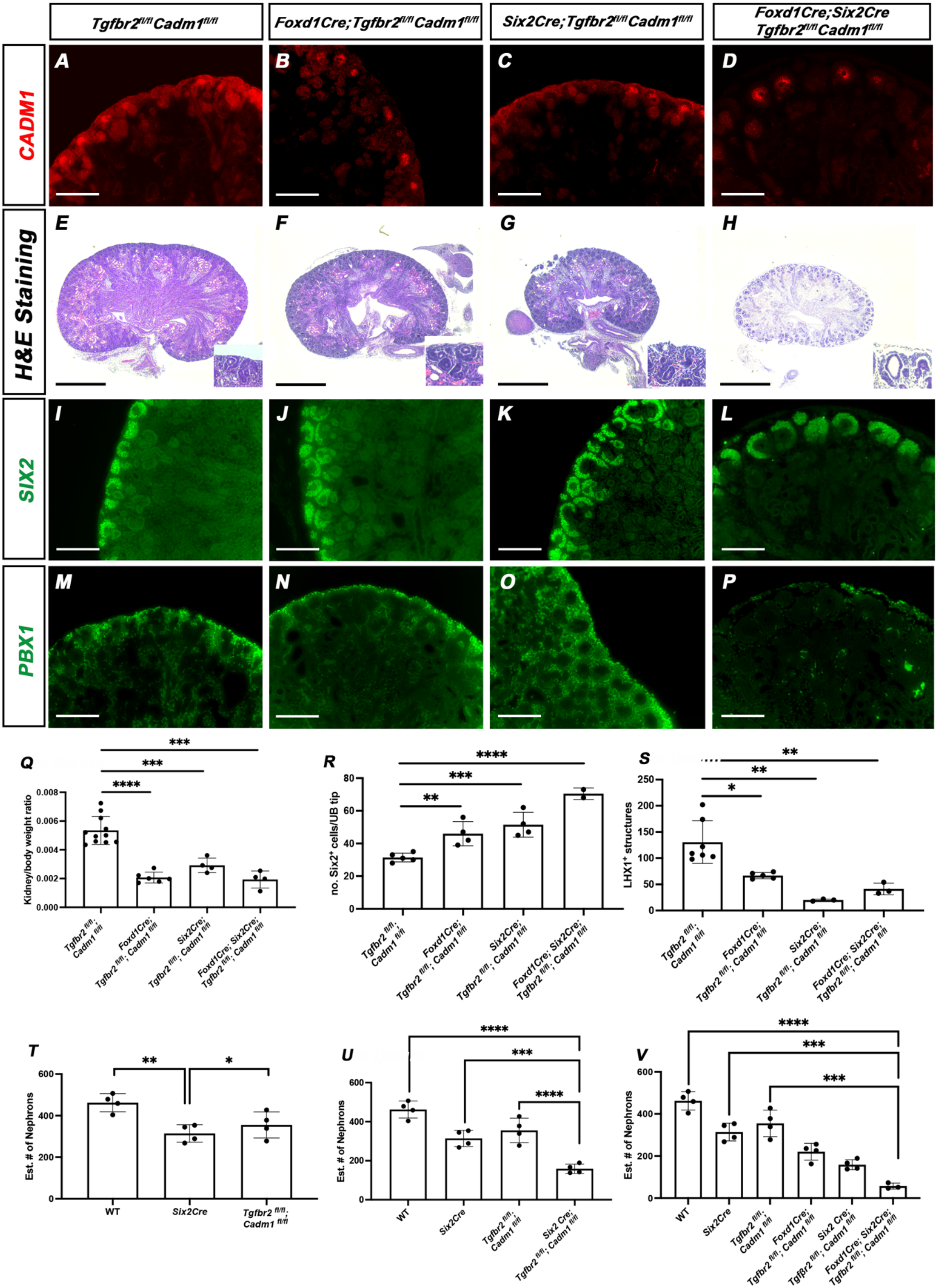
Murine nephrogenesis is regulated by *Cadm1* in a Tgfbr2-dependent manner. (A–D) CADM1 immunostaining in E18.5 embryonic kidneys validates mutant genotyping, demonstrating absence of CADM1 expression in *LoxP*-targeted regions, including the *Foxd1^+^* stromal compartment (3A), *Six2^+^* nephrogenic lineage (3C), and combined lineage populations (3D) (n = 2–3 littermates, Scale bar= 20 µm). E-H) H&E staining of mid-sagittal sections of control and mutant E18.5 embryonic kidneys (n=2-3 littermates, Scale bar= 50 µm). (I-L) SIX2 immunostaining marking cap mesenchyme and SIX2^+^ NPCs in control and mutant in E18.5 embryonic kidneys (n=2-3 littermates, Scale bar= 20 µm). (M-P) PBX1 immunostaining visualizing cortical stroma in control and mutant E18.5 embryonic kidneys (n=2-3 littermates, Scale bar= 20 µm). Q) Kidney to body weight ratio analysis between control and mutant E18.5 embryonic kidneys. R) Quantification of SIX2^+^ NPCs per ureteric bud in control and mutant E18.5 embryonic kidneys (n=2-3 littermates). S) Quantification of LHX1^+^ nephron intermediate structures in control and mutant kidneys (n=2-3 littermates). T) Estimated number of nephrons in E18.5 embryonic kidneys from control lines - wildtype, *Six2Cre* and *Tgfbr2^fl/fl^;Cadm1^fl/fl^*. (n=2-3 littermates). U) Estimated number of nephrons compared between control and *Six2Cre*;*Tgfbr2^fl/fl^;Cadm1^fl/fl^* E18.5 embryonic kidneys (n=2-3 littermates). V) Estimate number of nephrons comparison between control lines and *Foxd1Cre;Six2Cre*;*Tgfbr2^fl/fl^;Cadm1^fl/fl^* E18.5 embryonic kidneys (n=2-3 littermates). Values represent mean ± SEM; significance assessed by unpaired Student’s t-test (*P < 0.05, **P <0.0, ***P <0.001, ****P < 0.0001).

Our published work showed that mice with *Tgfbr2* deficiency in *Foxd1+* cells are characterized by disrupted capsule formation, a loosely packed stroma but no significant deleterious effect on nephron number despite a 28% increase of SIX2^+^ cells/UB tip (Rowan et al., 2018). In contrast, mice with both *Cadm1* and *Tgfbr2* deficiency in *Foxd1+* cells demonstrated kidney hypoplasia (Fig. 4F) with a 61% decrease in kidney:body weight (Fig. 4Q), and more severe disorganization of cortical tissue elements with irregular stromal patterning and a loosely packed renal capsule (Fig. 4F) compared to *Cadm1^fl/fl;^Tgfbr2^fl/fl^* mice (Fig. 4E). Further, *Foxd1Cre;Tgfbr2^fl/fl^;Cadm1^fl/fl^* mice were characterized by a 142% increase in the number of SIX2^+^ cells/UB tip (P = 0.004) (Fig. 4R), a 48.8% decrease in the number of LHX1^+^ intermediate nephrogenic structures (P=0.007) (Fig. 4S), and a 39% decrease in nephron number compared to *Cadm1^fl/fl;^Tgfbr2^fl/fl^* mice (P=0.01) (Fig. 4T).

For the combined deletion of *Cadm1* and *Tgfbr2* in Six2⁺ NPCs (*Six2Cre;Tgfbr2^fl/fl^;Cadm1^fl/fl^* mice), we first considered the phenotype of *Tgfbr2* deficiency alone. As previously reported by Rowan et al (Rowan et al., 2018), deletion of *Tgfbr2* in *Six2⁺* NPCs did not alter overall patterning of renal tissue including cortical stromal patterning, and the number of SIX2⁺ nephrogenic progenitors per ureteric bud (UB) tip remained unchanged, despite a moderate but significant 18% reduction in nephron number (Rowan et al., 2018). In contrast, combined deletion of *Cadm1* and *Tgfbr2* resulted in marked renal hypoplasia (Fig. 4G), characterized by a 45% reduction in the kidney weight:body weight ratio (P = 0.0004) (Fig. 4Q) accompanied by significant disruption of stromal patterning (Fig. 4F). Consistent with these morphological abnormalities, SIX2 immunostaining revealed a 64% increase in the number of SIX2⁺ cells per UB tip compared with *Cadm1^fl/fl;^Tgfbr2^fl/fl^* mice (P=0.0008) (Fig. 4R). This expansion of the progenitor cell compartment was associated with a 84.6% reduction in the number of LHX1⁺ intermediate nephrogenic structures (P =0.0019) (Fig. 4S, Fig.S6), indicating impaired progression of nephron progenitors toward differentiation. To determine the impact of these changes on nephron endowment, total nephron number was quantified across all genotypes, including WT, *Tgfbr2^fl/fl^*;Cadm1 *^fl/fl^*, and *Six2Cre* controls. Consistent with previous findings (Perl et al., 2024), *Six2Cre* kidneys exhibited a 32% reduction in nephron number relative to WT kidneys (P = 0.0027) and a 11.6% reduction compared with *Tgfbr2^fl/fl^*;Cadm1 *^fl/fl^* kidneys (P = 0.5707), reflecting the known effect of the *Six2Cre* transgene on nephron endowment (Fig. 4T). However, combined deletion of *Cadm1* and *Tgfbr2* in *Six2⁺* NPCs resulted in a substantially more severe phenotype, with nephron number reduced by 65%, compared to WT (P < 0.0001), 49% compared to *Six2Cre* kidneys (P=0.0007), and 55% compared to *Tgfbr2^fl/fl^*;Cadm1 *^fl/fl^* control kidneys (P = 0.0011) (Fig. 4U). These findings reveal a pronounced nephron deficit attributable to the combined loss of *Cadm1* and *Tgfbr2*.

Next, we investigated the effect of combined deletion of *Cadm1* and *Tgfbr2* in both stromal and nephrogenic lineages. Previously, our data showed that deletion of *Tgfbr2* in both *Foxd1⁺* stromal cells and *Six2⁺* nephron progenitor cells disrupted renal capsule formation and reduced nephron endowment by approximately 50%, accompanied by an approximately 20% increase in the number of SIX2⁺ cells per ureteric bud tip (Rowan et al., 2018). In comparison, simultaneous deletion of both *Cadm1* and *Tgfbr2* in *Foxd1⁺* stromal and *Six2⁺* NPCs produced the most severe phenotype, characterized by pronounced renal hypoplasia with a 64% reduction in kidney:body weight (P < 0.0001), detachment of the renal capsule, poorly defined nephron precursors, and a marked decrease in overall cellular density (Fig. 4H). Consistent with these severe defects, quantification of SIX2⁺ progenitors revealed a 124.5% increase in the number of SIX2⁺ cells per ureteric bud tip compared with controls (P < 0.0001) (Fig. 4L–4R). This expansion of the progenitor population was accompanied by a 66% reduction in LHX1⁺ intermediate nephrogenic structures (P=0.0068) (Fig. 4S), indicating impaired progression toward nephron differentiation. Furthermore, total nephron number was dramatically reduced, with an 84% decrease compared to *Tgfbr2^fl/fl^*;Cadm1 *^fl/fl^* control kidneys (P=0.0005), and an 81.7% decrease compared with *Six2Cre* kidneys (P = 0.0002) (Fig. 4V). Together, these findings demonstrate that concurrent loss of *Cadm1* and *Tgfbr2* severely disrupts nephron progenitor differentiation and renal morphogenesis, supporting a model in which *Cadm1* functions in concert with *Tgfbr2* signaling to regulate nephrogenesis.

### NCAM functions downstream of TGFBR2 in association with CADM1

Our bioinformatic analysis of RNA expression in E13.5 kidney tissue with *Tgfbr2*-deficiency in both *FoxD1+* and *Six2+* cells also identified *Ncam* as a significantly downregulated gene (Fig. 1). Given that both NCAM and CADM1 belong to the immunoglobulin cell adhesion molecule (IgCAM) family and that NCAM is a well-described marker of intermediate nephrogenic structures (M. Abbate, D. Brown, & J. V. Bonventre, 1999; Kapur & Rakheja, 2011; Klein, Langegger, Goridis, & Ekblom, 1988), we next investigated *NCAM* function in the context of TGFB–CADM1 signaling. In contrast to the positive effect of TGFB1 on CADM1 protein levels, treatment of HEK-293T cells with human recombinant TGFb1 protein for 120 minutes neither resulted in a detectable change in NCAM expression compared with that in untreated controls as indicated by immunofluorescent identification of NCAM (Fig. 5A), nor in a quantitatively assessed alteration in NCAM protein levels (Fig. 5B). To further investigate the dependency of NCAM expression on TGFBR2 and CADM1, we used siRNA to decrease levels TGFBR2 or CADM1 or both of these proteins simultaneously in HEK-293T cells. Analysis of NCAM expression by immunofluorescence revealed that knockdown of *Cadm1, Tgfbr2*, or both of these gene transcripts resulted in a marked reduction in NCAM immunostaining intensity localized to the plasma membrane in HEK-293T cells (Fig. 5A). Consistent with these *in vitro* findings, NCAM immunostaining of E18.5 *Foxd1Cre;Six2Cre;Tgfbr2^fl/fl^;Cadm1^fl/fl^* embryonic kidneys revealed reduced NCAM expression within the renal cortex compared to controls (Fig. 5F). Interestingly, western blot analysis of HEK-293T lysates following siRNA-mediated *CADM1* knockdown did not demonstrate a significant reduction in total NCAM protein levels (Fig. 5E) despite the clear decrease observed by NCAM immunofluorescence staining (Fig. 5A), suggesting that plasma membrane NCAM expression is specifically sensitive to the co-expression of TGFbR2 and CADM1. To further investigate the molecular relationship between NCAM, CADM1, and TGFBR2, we performed co-immunoprecipitation assays using HEK-293T cell protein lysates. Immunoprecipitation of CADM1 followed by immunoblotting for NCAM identified a distinct NCAM band at the expected molecular weight (∼125 kDa), indicating interaction between CADM1 and NCAM (Fig. 5D). In contrast, co-immunoprecipitation of TGFBR2 with NCAM revealed a very weak NCAM band (Fig. 5C), suggesting a much weaker, or, alternatively, no significant association between TGFBR2 and NCAM. Together, these results indicate that NCAM functions downstream of TGFBR2 in association with CADM1.

**Figure 5.**
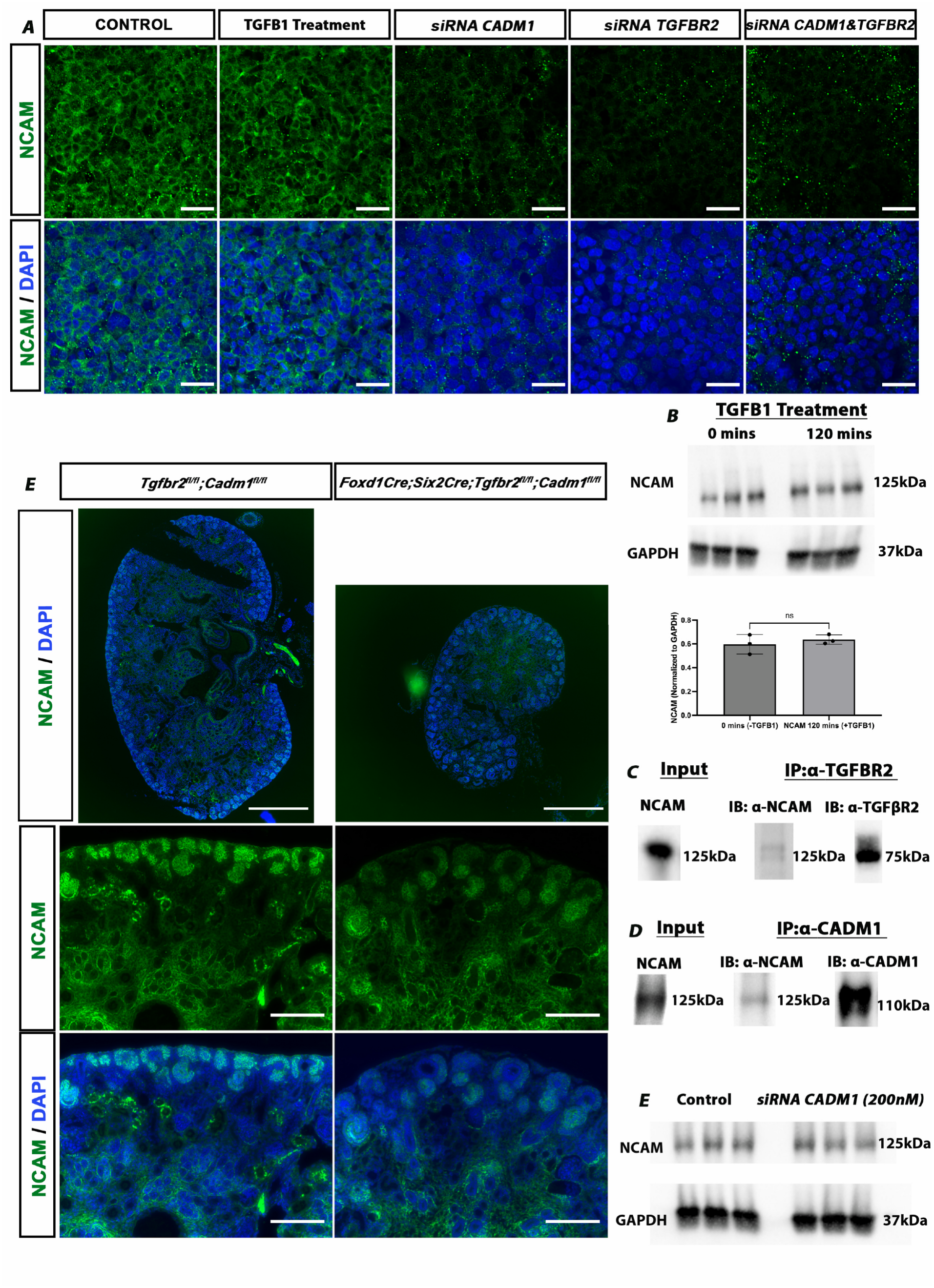
NCAM acts downstream of TGFBR2 in conjunction with CADM1. A) NCAM immunostaining in HEK293T cells under control conditions and following different treatments, including TGFB1 protein (10 ng/mL), CADM1 siRNA (200 µM), and TGFBR2 siRNA (30 µM) (n = 3, Scale bar= 20 µm). B) Western blot analysis of NCAM in HEK-293T cells shows that TGFB1 (10 ng/µL) treatment has no effect on NCAM expression level (n = 3, P<0.5).C) Co-immunoprecipitation in HEK-293T cells demonstrates that NCAM (∼125 kDa) interacts weakly with TGFBR2 (∼75 kDa). Input controls confirm NCAM expression (n=3). D) Co-immunoprecipitation in HEK-293T cells shows that NCAM interacts with CADM1. Immunoprecipitation of CADM1 protein (∼110 kDa) pulls down NCAM (∼125 kDa,). Input controls confirm NCAM expression (n=3). E) Western blot analysis of NCAM in HEK-293T cells showing that knocking down CADM1 by siRNA has no effect on NCAM expression level (n = 3). F) NCAM immunostaining reveals loss of NCAM expression in cortical stroma in E18.5 *Foxd1Cre;Six2Cre*;*Tgfbr2^fl/fl^;Cadm1^fl/fl^* embryonic kidneys (n=2 littermates, Scale bar= 50 µm and 20 µm).

## Discussion

Nephron formation is a highly coordinated developmental process that requires the integration of transcriptional programs, signaling pathways, and cell adhesion networks to drive the migration and epithelialization events required for the MET of nephron progenitor cells into mature epithelial structures (Khoshdel Rad, Aghdami, & Moghadasali, 2020; O’Brien & McMahon, 2014; Oxburgh, 2018). Here, we identify CADM1 as a critical downstream target of TGFBR2 signaling and demonstrate that both CADM1 and NCAM are associated with TGFB/TGFBR2-mediated regulation of nephrogenesis. Our results provide new mechanistic insights into how stromal-derived TGFB signals influence cell adhesion programs required for MET and nephron formation and provide a framework for how stromal cues regulate epithelial differentiation during kidney development.

### CADM1 as a TGFBR2-responsive regulator of nephrogenesis

Multiple independent lines of evidence, presented here, establish CADM1 as a transcriptional and functionally responsive component of TGFB signaling during kidney development. Transcriptomic and pathway analyses of *Foxd1^+^* stromal and *Six2*^+^ *Tgfbr2*-deficient mutant kidneys revealed CADM1 among the most significantly downregulated genes alongside a suppression of cell adhesion pathways. This reduction was confirmed by both bulk and single cell RNA sequencing (Rowan et al., 2018). *In silico* analysis further identified conserved Smad2/3 binding motifs at the *Cadm1* locus, supporting direct transcriptional control downstream of canonical TGFB signaling. Functionally, *in vitro* TGFB1 stimulation induced a rapid increase in CADM1 protein levels, reaching ∼197% of baseline within 120 minutes, consistent with an early response gene profile. This was complemented by co-immunoprecipitation data demonstrating a physical association between CADM1 and TGFBR2, suggesting integration of CADM1 into a membrane-associated signaling or adhesion complex. This type of interaction is not without precedent, as TGFBR2 is increasingly recognized to interact with multiple cell adhesion molecules at the cell plasma membrane. Within the immunoglobulin superfamily of CAMs, to which CADM1 belongs, PECAM-1 interacts with the TGFβ receptor complex: in primary human CD4⁺ T cells, PECAM-1 co-immunoprecipitated with TGFBR1 and TGFBR2, and proximity ligation assay confirmed that the PECAM-1 and TGFBR1 and TGFBR2 proteins lie within 40 nm of one another, an interaction enhanced by TGFβ signalling stimulation (Newman et al., 2016). Comparable protein interactions have been reported for classical adhesion receptors. In primary human esophageal keratinocytes, E-cadherin binds TGFBR2 through the extracellular domains of both proteins, with TGFBR1 recruited to the complex, and TGFBR2-mediated signaling in three-dimensional culture requires intact E-cadherin function (Andl et al., 2006). Integrin β3 lies in close proximity to TGFBR2, an association enhanced on rigid substrates (Page et al., 2015), and at a larger scale, integrin-rich focal adhesions organize the distribution of TGFβ receptors at the cell surface, thereby linking receptor assembly and signaling to cellular tension (Rys et al., 2015). Together, these findings position CADM1 as both a transcriptionally regulated target and a structurally engaged component of the TGFB signaling network that links stromal signaling activity to adhesion-dependent processes required for kidney morphogenesis.

### The unexpected dispensability of *Cadm1* alone

A surprising finding in these studies is that *Cadm1* deletion alone was insufficient to disrupt nephrogenesis. Despite robust expression of CADM1 within stromal cells, nephron progenitors, and ureteric compartments, *Cadm1* deficiency in *Foxd1⁺* stromal cells, *Six2⁺* NPCs, or both lineages simultaneously exhibited normal kidney architecture, preserved nephron progenitor populations, and normal nephron endowment. These observations indicate that CADM1 is dispensable for kidney development under physiological conditions. This preserved developmental trajectory stands in sharp contrast to the severe phenotypes observed following *Tgfbr2* deletion, where disruption of stromal signaling leads to marked defects in renal capsule structure, nephron formation and progenitor regulation (Rowan et al., 2018). A mechanistic explanation for this apparent dispensability is the high degree of redundancy and plasticity within the cell adhesion network during mammalian organogenesis, where overlapping functions among adhesion molecules often compensate for the loss of individual family members and thereby mask overt developmental phenotypes (Colombo & Meldolesi, 2015; Dahl et al., 2002; Smart, Oleksak, & Hartsough, 2021). CADM1 belongs to the immunoglobulin superfamily of cell adhesion molecules (CAMs), a broadly expressed group characterized by overlapping spatial and functional profiles during organogenesis (Horstkorte & Fuss, 2012; Smart et al., 2021). Within this network, multiple adhesion molecules-including NCAM, L1CAM, and other family members-are co-expressed during nephron formation and exhibit partially redundant roles in mediating cell to cell adhesion, epithelial stabilization, and morphogenetic transitions (Kerrigan, McGill, Davies, Andrews, & Sandy, 1998; Murakami, Kasai, Masuda, Ichihara, & Ito, 2025). This redundancy is especially important during the mesenchymal to epithelial transition (MET), where several overlapping adhesion systems can independently sustain initial cell to cell contacts, promote cortical actin organization, and preserve tissue integrity. Consequently, loss of a single component whether within cadherins to cadherins (Dahl et al., 2002; Der, Bugacov, Briantseva, & McMahon, 2024; Le Bras, Taubenslag, & Andl, 2012) or CAMs to CAMs (Colombo & Meldolesi, 2015) is often buffered by compensatory adhesion pathways.

### Additive impact of *Cadm1* deletion on *Tgfbr2* signaling in nephrogenesis and MET regulation

The lack of a phenotype in *Cadm1*-deficient kidneys stands in contrast with the markedly more severe defects observed upon combined loss of *Cadm1* and *Tgfbr2*. The perturbations caused by deficiency of both *Cadm1* and *Tgfbr2* are more severe than those caused by *Tgfbr2* deficiency alone and indicate that these genes function cooperatively during kidney development with an additive interaction between *Cadm1* loss and *Tgfbr2* deficiency. Stromal *Foxd1⁺* deletion of *Tgfbr2* alone causes capsule disruption with a 28% increase in *SIX2⁺* progenitors and only a partial reduction in nephron endowment, indicating a limited impact on nephrogenesis (Rowan et al., 2018). In contrast, simultaneous deletion of *Tgfbr2* and *Cadm1* markedly worsened the developmental phenotype, resulting in renal hypoplasia, severe cortical disorganization, disruption of renal capsule integrity, expansion of the SIX2⁺ nephron progenitor population, a substantial reduction in LHX1⁺ nephron intermediate structures, and impaired nephron formation. A similar cooperative effect is observed within Six2⁺ nephron progenitors, where loss of *Tgfbr2* alone produces only a relatively mild nephrogenic defect (Rowan et al., 2018), whereas combined deletion of *Tgfbr2* and *Cadm1* leads to pronounced accumulation of undifferentiated SIX2⁺ cells, a marked decline in nephron endowment, and a severe reduction in nephron intermediate structures. The most profound phenotype occurs when both genes are deleted simultaneously in stromal and nephron progenitor compartments, producing extensive renal capsule detachment, expansion of disorganized cap mesenchyme, dramatic impairment of nephron differentiation, and near-complete loss of nephron formation. Together, these findings demonstrate that CADM1 and TGFβR2 function cooperatively across both stromal and nephrogenic lineages to coordinate progenitor differentiation, mesenchymal to epithelial transition, and nephron development. This progressive increase in phenotypic severity suggests that CADM1 and TGFB signaling converge on key developmental processes governing nephron formation and progenitor maintenance. A central feature of nephrogenesis is the MET, during which nephron progenitors acquire epithelial characteristics and assemble into pretubular aggregates, RVs, and nephron intermediate structures (O’Brien & McMahon, 2014; Oxburgh, 2018). Cell adhesion molecules play fundamental roles throughout this process by regulating cell to cell interactions, epithelial polarity, and tissue organization (Carroll & Das, 2011; Costantini & Kopan, 2010; Dahl et al., 2002). Our findings suggest that CADM1 contributes to these events downstream of TGFB signaling. The reduction in LHX1⁺ nephron intermediates observed in compound mutants is consistent with impaired progression through early epithelial differentiation stages. Moreover, the disrupted stromal architecture and expansion of the undifferentiated SIX2⁺ population indicate that appropriate adhesive interactions may be necessary for progenitors to exit the self-renewing state and initiate epithelialization. Collectively, our data indicate that CADM1 is not an essential structural determinant of nephrogenesis under baseline conditions, but instead functions as a context-dependent modulator of epithelial organization whose role becomes critical only when upstream TGFB signaling is compromised.

### NCAM is associated with both TGFBR2 and CADM1-dependent pathways

The identification of NCAM as an additional TGFB-responsive adhesion molecule further supports the importance of cell adhesion networks during nephrogenesis. NCAM is a well-established marker of pretubular aggregates, renal vesicles, and other early nephrogenic structures and has been implicated in epithelial differentiation during kidney development (Mauro Abbate, Dennis Brown, & Joseph V. Bonventre, 1999; Kapur & Rakheja, 2011; Klein et al., 1988). Our transcriptomic analyses identified reduced *Ncam* expression in kidneys with *Tgfbr2*-deficiency in both *Foxd1^+^* stromal and *Six2^+^* NPCs. In vitro, decreased levels of either TGFBR2 or CADM1 decreased NCAM immunostaining at the cell surface. Furthermore, NCAM physically associated with CADM1, whereas interaction with TGFBR2 appeared present but weak. These observations suggest that CADM1 and NCAM participate within a common adhesion network regulated by TGFB signaling and support a model in which TGFB signaling regulates multiple adhesion related processes that collectively promote epithelial differentiation during nephrogenesis. A limitation of this study is that biochemical interaction and TGFB1 induction assays were performed in HEK-293T cells rather than mouse embryonic kidney tissue, although this system was chosen based on strong conservation between human and mouse CADM1 and TGFBR2 (98.6% and 94.2% identity, respectively). Future *in vivo* validation in mouse embryonic kidneys will be required to confirm CADM1–TGFBR2 and CADM1–NCAM complex formation in nephrogenic lineages. The association between CADM1 and NCAM is particularly notable in the context of polysialylation (polySia), a post-translational modification mediated by polysialyltransferases that modulates the adhesive properties of cell adhesion molecules and regulates cell migration and tissue morphogenesis (Hane, Kitajima, & Sato, 2022; Niculovic et al., 2025; Rivero et al., 2021). During kidney development, polySia is enriched in nephron progenitors and endothelial populations and decreases as nephron maturation progresses, highlighting its role in early morphogenetic processes (Niculovic et al., 2025). Both NCAM and CADM1 can be modified by ST8SIA2 and ST8SIA4, and loss of polysialylation or NCAM function disrupts glomerular microvascular development, underscoring its functional importance in nephrogenesis (Hane et al., 2022; Niculovic et al., 2025; Rivero et al., 2021). Although not directly assessed here, the coordinated regulation of CADM1 and NCAM by TGFB signaling suggests that TGFB may influence polysialylation-dependent remodeling of adhesion properties, thereby contributing to the dynamic control of cell–cell interactions required for kidney development.

Collectively, our data support a model in which Hedgehog signaling acts upstream of a stromal TGFB–TGFBR2 axis that coordinates renal stromal patterning and nephrogenesis. In *Foxd1⁺* stromal cells, Hedgehog–GLI3 signaling establishes stromal identity and cortical organization while promoting TGFB pathway components, which then signal through *Tgfbr2* to regulate downstream adhesion programs involving CADM1 and NCAM to maintain stromal integrity and a niche for nephron formation (Fig. 6A). In *Six2⁺* nephron progenitors, the same TGFBR2-dependent adhesion network facilitates cell–cell interactions and epithelialization required for MET and progression through nephron intermediate stages (Fig. 6A). Within this framework, CADM1 acts as a context-dependent effector rather than an essential determinant, as its loss alone is buffered by redundant adhesion mechanisms, whereas *Tgfbr2* deletion reduces multiple adhesion genes without fully collapsing development. However, combined loss of *Tgfbr2* and *Cadm1* overwhelms this compensatory network, leading to severe disruption of stromal architecture, expansion of undifferentiated SIX2⁺ progenitors, impaired LHX1⁺ nephron intermediate formation, and marked nephron loss, collectively positioning *Tgfbr2* as the central regulator of a cooperative CADM1/NCAM adhesion module required for coordinated stromal–epithelial nephrogenesis (Fig. 6B).

**Figure 6.**
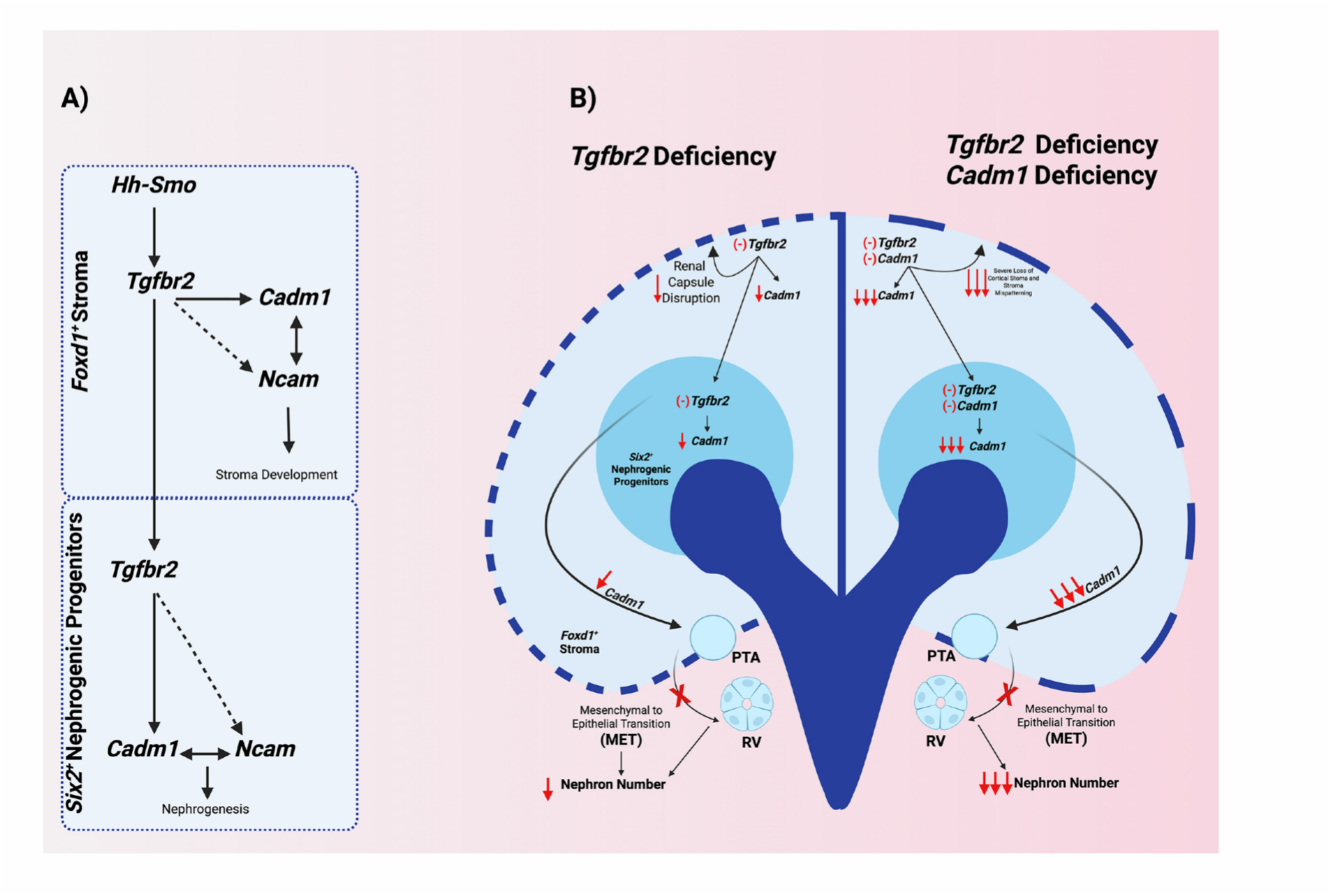
**Model of Hedgehog–Tgfbr2–Cadm1-Ncam signaling network governing stromal patterning and nephrogenesis in the developing mouse kidney**. A) Proposed Hedgehog–Tgfbr2–Cadm1 and Ncam interaction in *Foxd1^+^* stroma and *Six2^+^* NPCs. B) Our model summarizes the proposed signaling network coordinating stromal patterning and nephron formation during murine kidney development. In the control state, Hedgehog signaling in *Foxd1^+^* stromal cells is integrated through GLI3-dependent transcriptional regulation to establish proper stromal identity and spatial organization. This stromal program generates a niche that supports nephron progenitor maintenance and differentiation. Within this framework, Hedgehog signaling converges on stromal TGFB signaling, where TGFBR2 acts as a key downstream effector translating stromal positional cues into coordinated epithelial responses. TGFBR2 mediates these effects through regulation of cell adhesion networks, including CADM1 and NCAM, thereby promoting appropriate nephrogenesis and epithelial organization. In the mutant condition, disruption of this signaling axis impairs TGFBR2-dependent downstream regulation of CADM1 and NCAM, leading to defective stromal–epithelial communication. This results in altered stromal patterning, compromised nephron progenitor niche integrity, and aberrant nephrogenesis, ultimately disrupting normal kidney development.

## Supplementary figures legends

**Figure S1.**
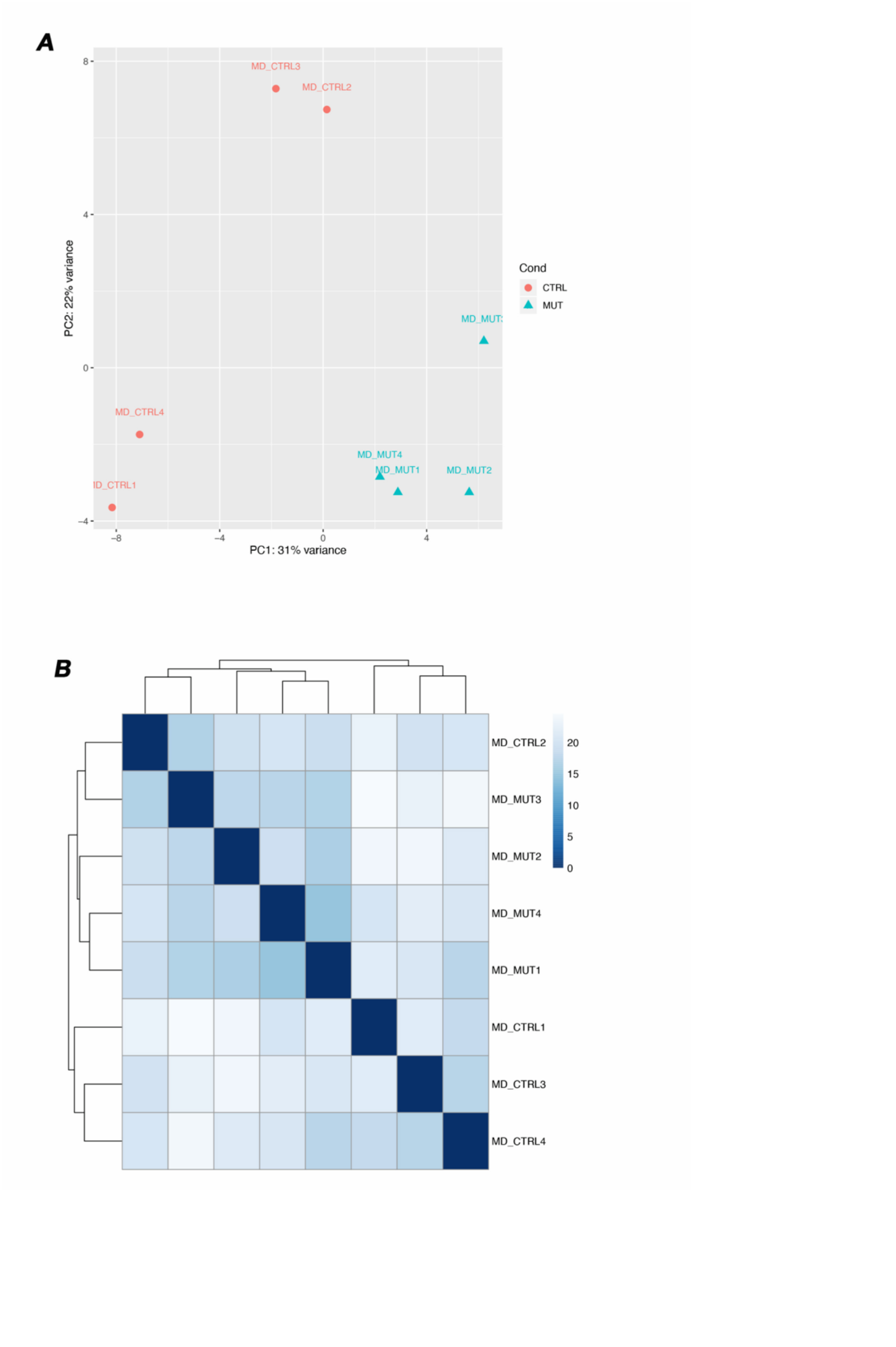
Quality control assessment of bulk RNA-seq datasets. (A) Principal component analysis (PCA) of control and mutant samples. (B) Sample clustering analysis showing distinct separation between control and mutant groups, with no overlap observed between the two conditions.

**Figure S2.**
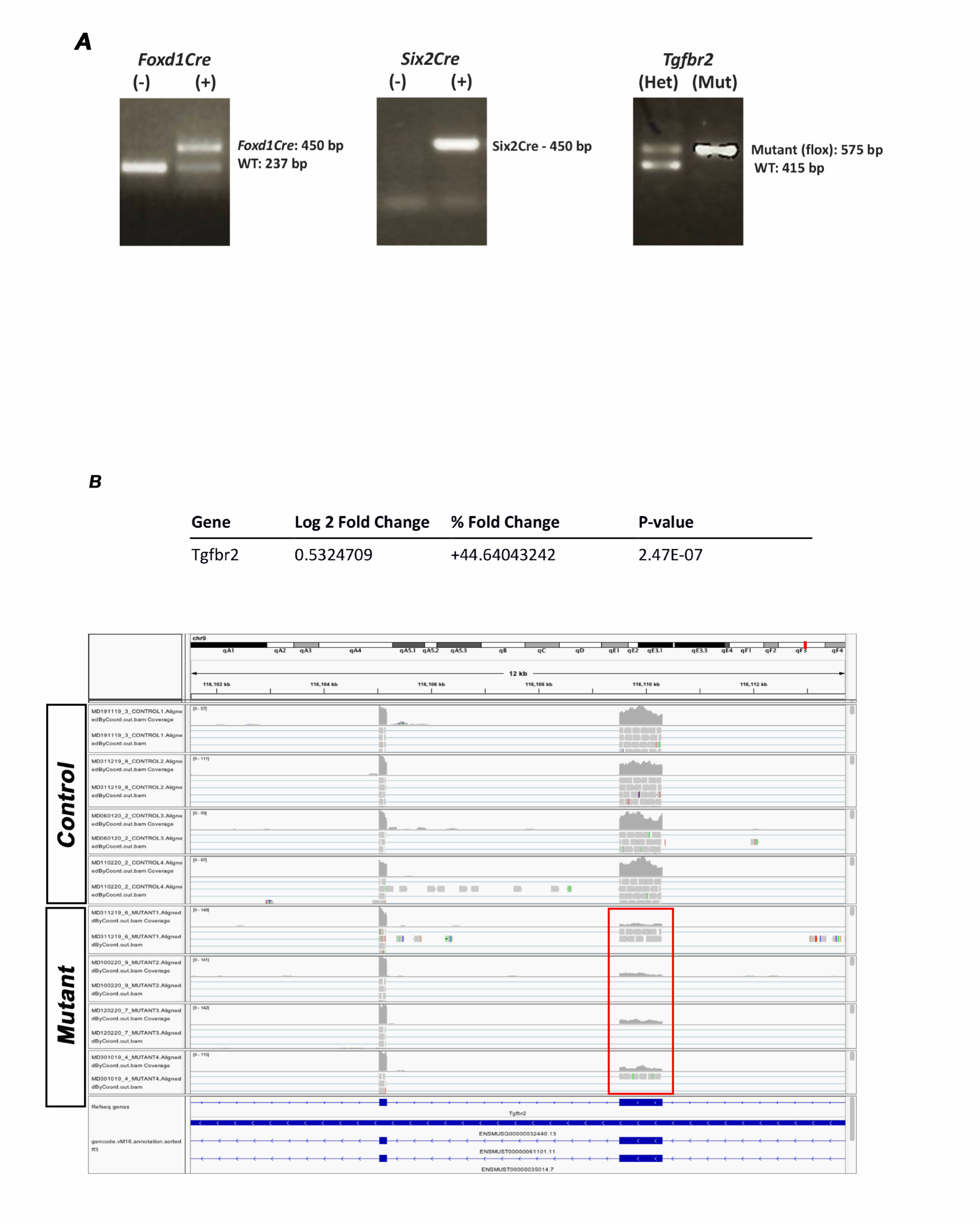
**Validation of successful *Tgfbr2* deletion in *Foxd1Cre;Six2Cre*;*Tgfbr2^fl/f^* mutant embryonic kidneys via Cre-loxp system**. A) Representative PCR genotyping followed by gel electrophoresis confirming negative and positive *Foxd1Cre*, *Six2Cre and Tgfbr2^fl/fl^* genotypes (mutant and heterozygous). B) Sashimi plot demonstrating exon 4 deletion of *Tgfbr2* in *Foxd1Cre;Six2Cre*;*Tgfbr2^fl/f^* mutant embryonic kidneys which is absent in control samples.

**Figure S3.**
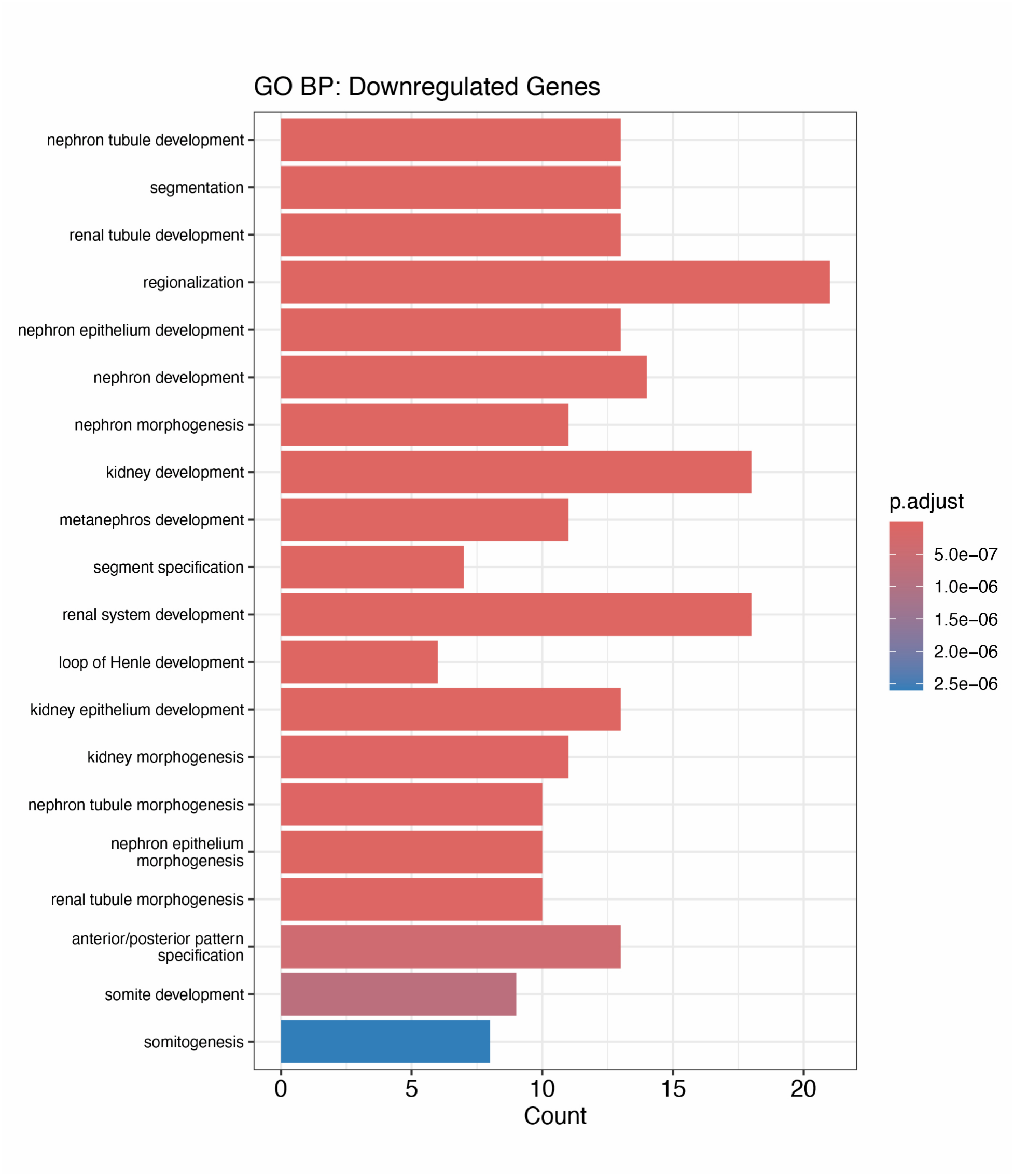
Gene Ontology (GO) enrichment analysis of downregulated differentially expressed genes (DEGs) in control versus *Foxd1Cre;Six2Cre*;*Tgfbr2^fl/lf^* E13.5 mutant embryonic kidneys. Biological process GO analysis of downregulated DEGs in *Foxd1Cre;Six2Cre*;*Tgfbr2^fl/f^* mutant kidneys reveals significant enrichment of terms associated with kidney development, nephrogenesis, and nephron morphogenesis.

**Figure S4.**
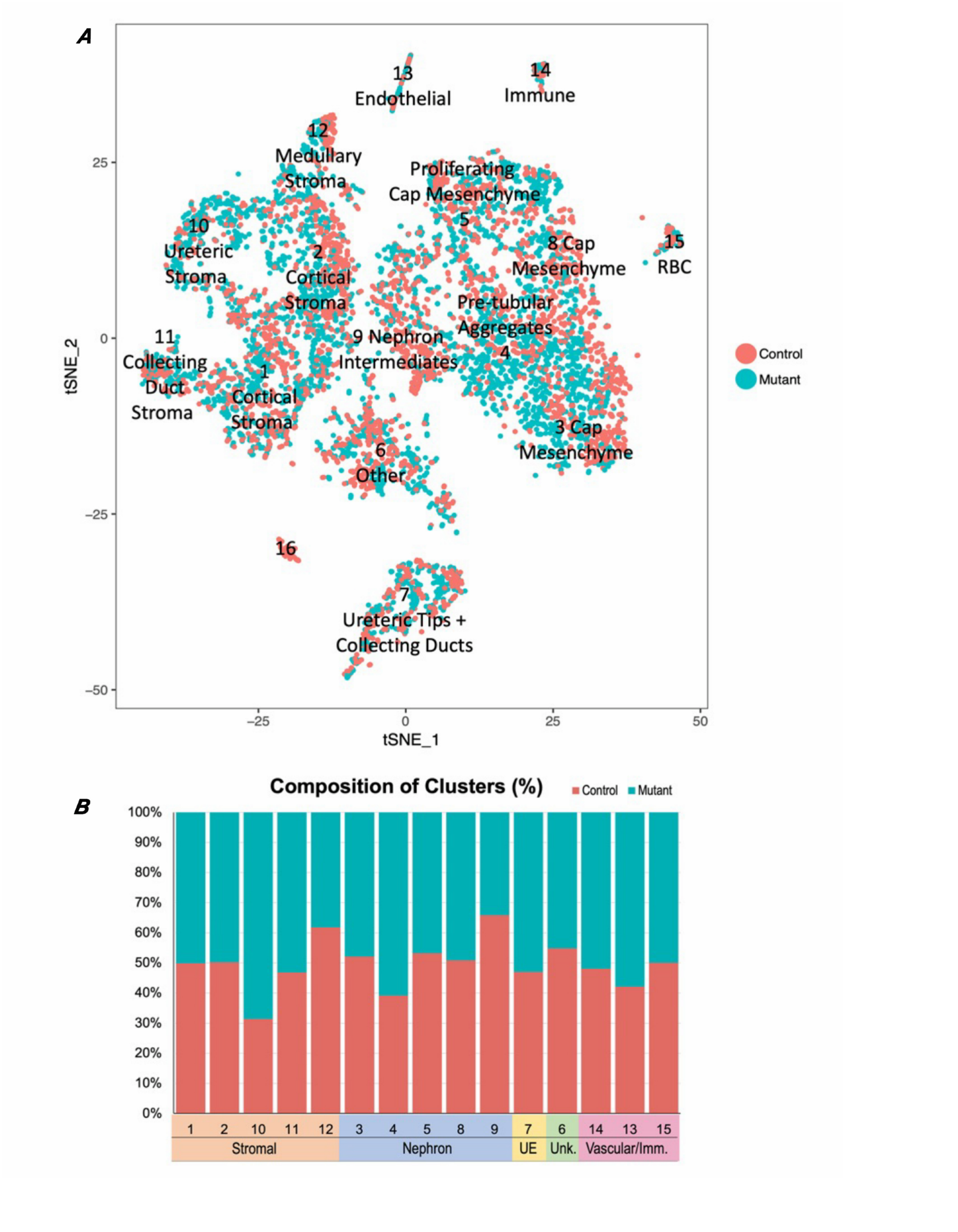
Quality control assessment of single-cell RNA sequencing (scRNA-seq) datasets from control and *Foxd1Cre;Six2Cre*;*Tgfbr2^fl/lf^* E13.5 mutant embryonic kidneys. A) t-SNE clustering of 1257 cells from control samples and 1882 cells from mutant samples showing integrated clustering with 16 identified cell populations. Control cells are shown in red and mutant cells in blue. B) Bar plot illustrating the proportional distribution (%) of each cluster across control and mutant samples. Clusters are categorized into four major groups: stroma, nephron, ureteric epithelium, vascular, and an additional unclassified population.

**Figure S5.**
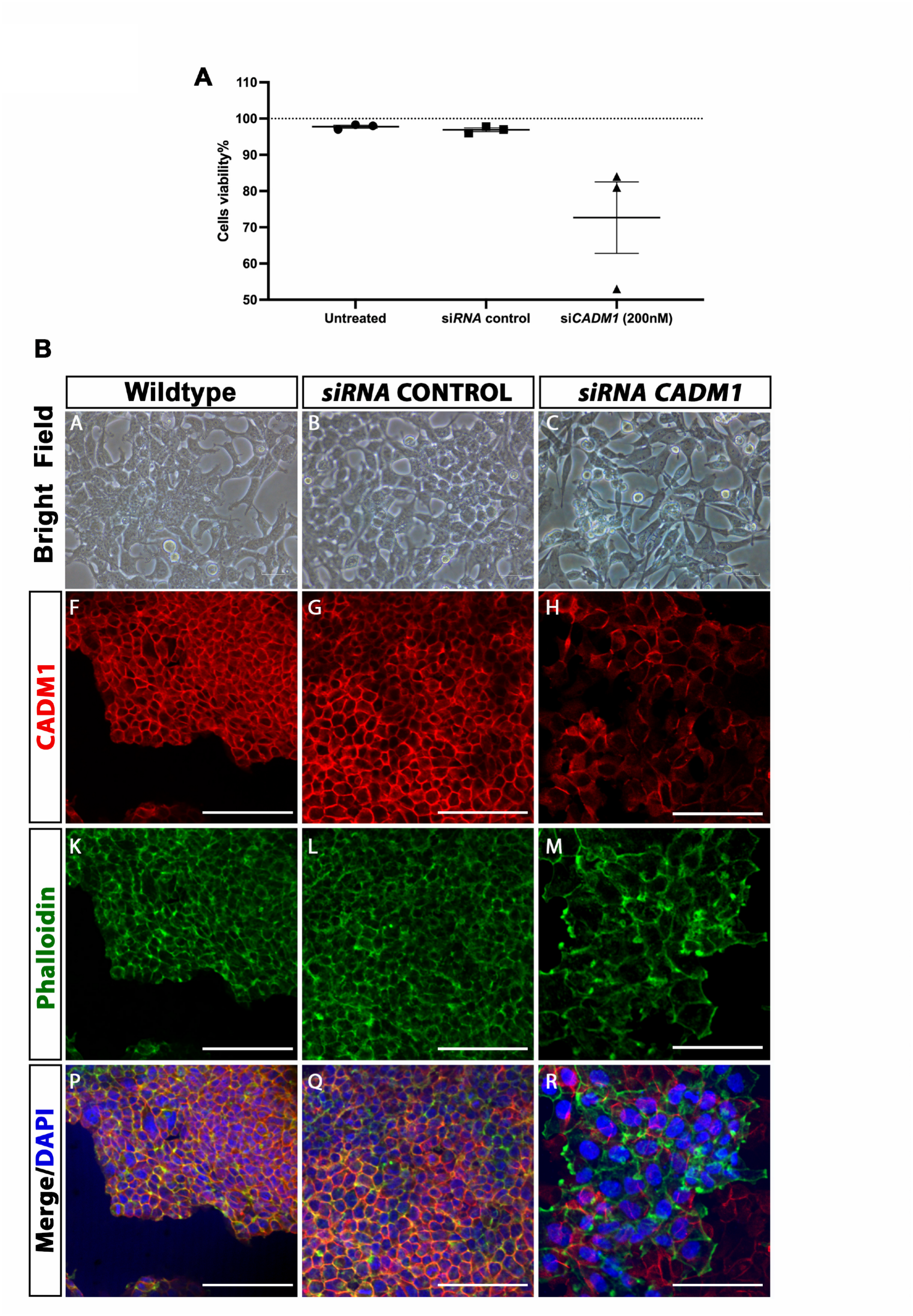
CADM1 depletion in HEK-T293 cells disrupts F-actin organization. A) HEK-T293 cell viability after *siRNA* control and *siCADM1* treatment. B) Immunostaining of CADM1 and Phalloidin in wildtype, *siRNA* control and *siCADM1* treated HEK-T293 cells.

**Figure S6.**
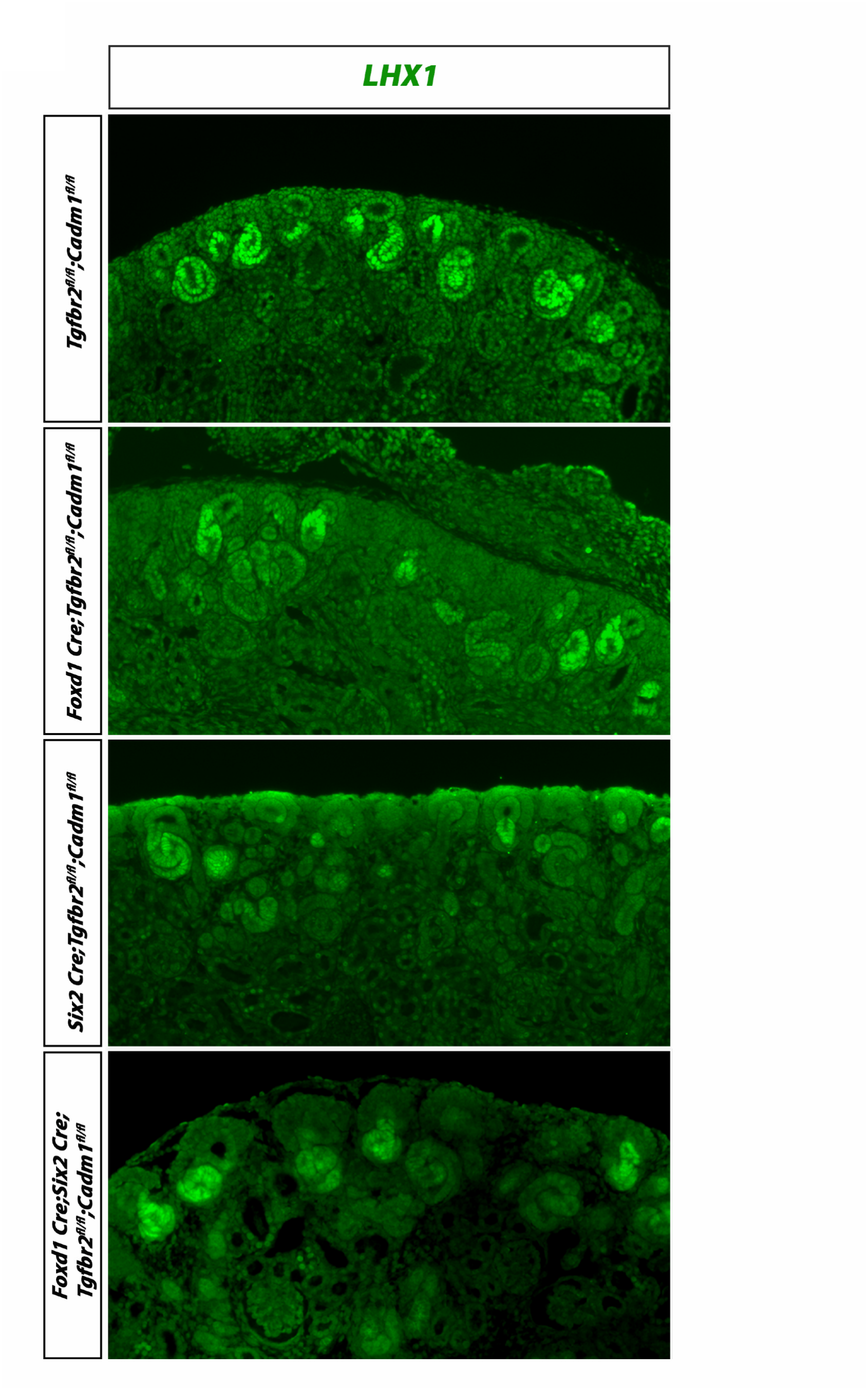
**A representative LHX1 immunostaining images of control, Foxd1Cre;Tgfbr^fl/fl^, Cadm^fl/fl^, Six2Cre;Tgfbr^fl/fl^, Cadm^fl/fl^ and Foxd1Cre;Six2Cre;Tgfbr^fl/fl^, Cadm^fl/fl^.**

## Supplementary Tables

**Supplementary Table 1.**
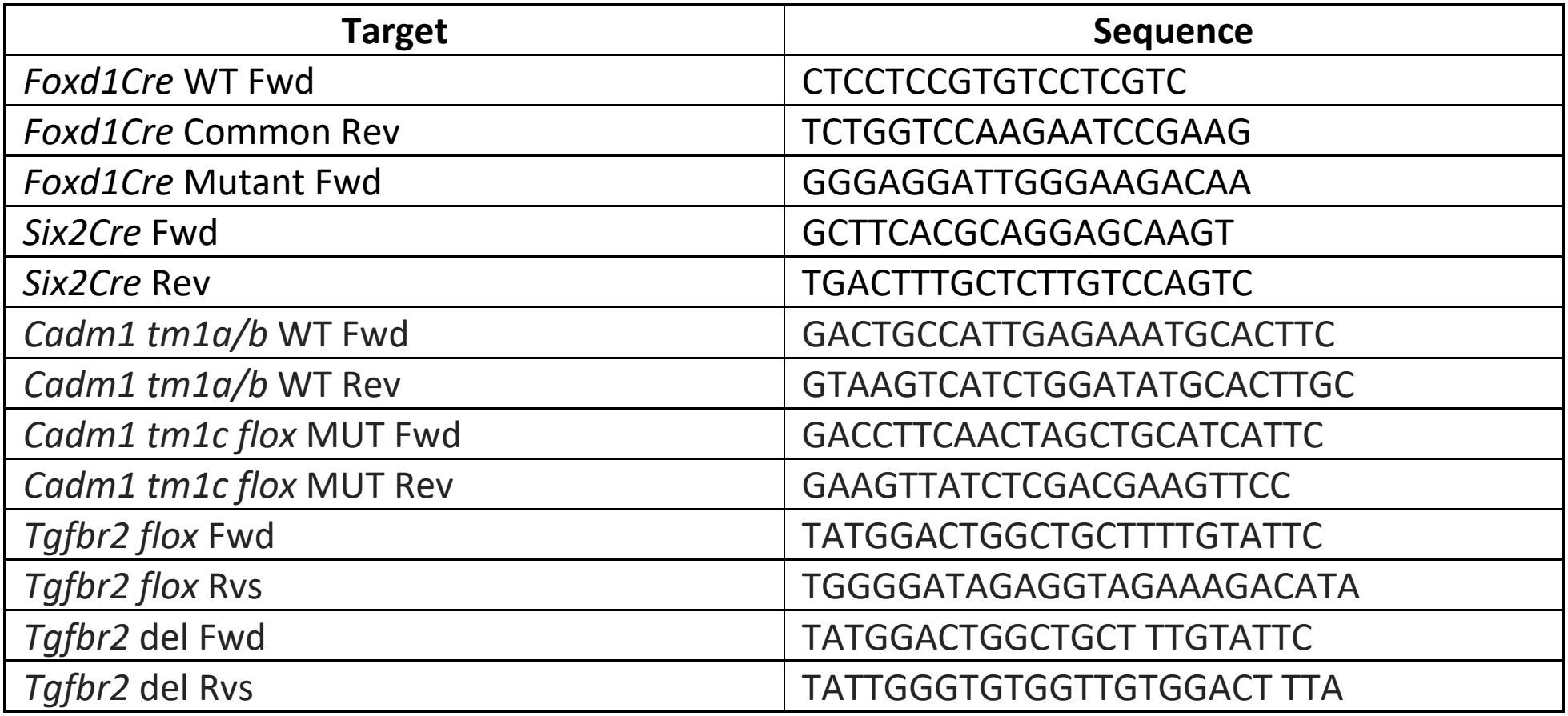
PCR primers used for mouse genotyping.

**Supplementary Table 2.**
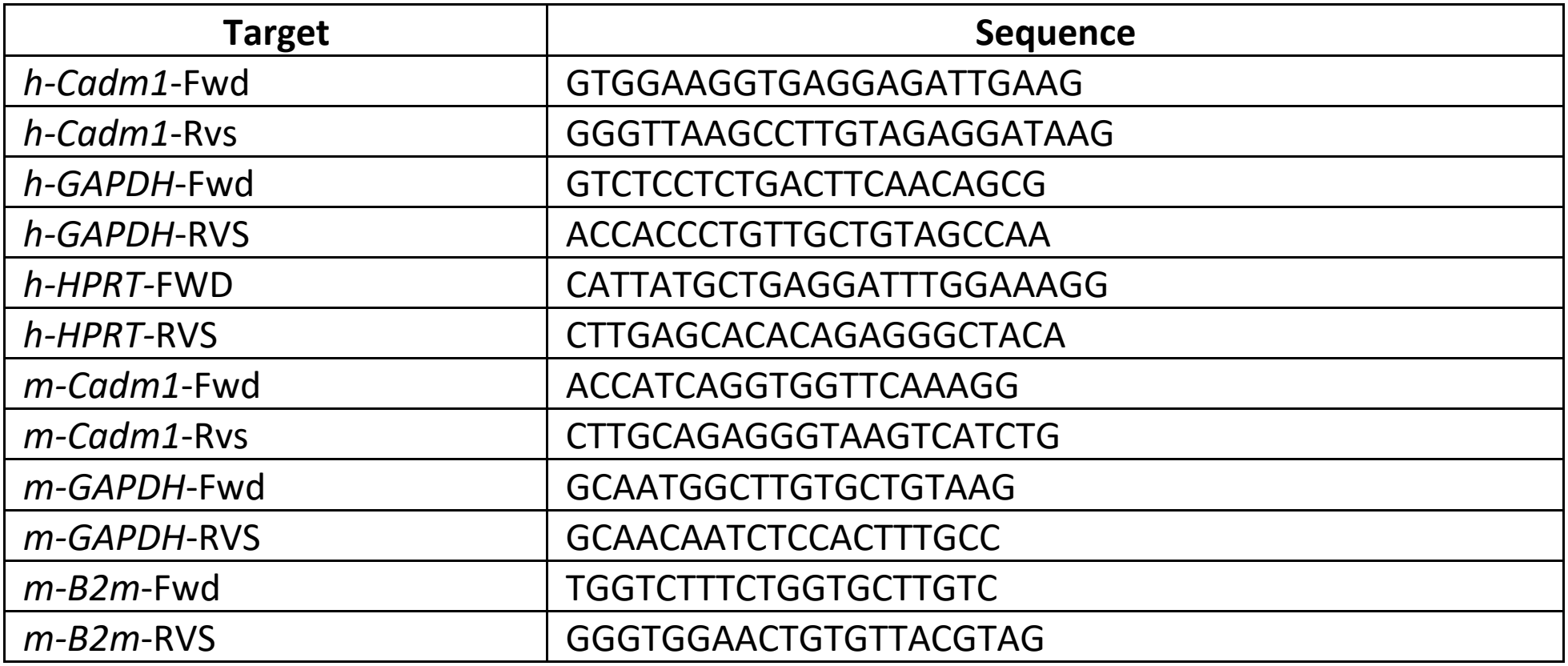
qPCR primers.

**Supplementary Table 3.** Bulk RNA-Seq and scRNA-Seq Samples.

| **Bulk RNA Sequencing** |  | **scRNA Sequencing** |  |
| **Control** | **Mutant** | **Control** | **Mutant** |
|---|---|---|---|
| MD191119-3<br>(CONTROL1) | MD311219-6<br>(MUTANT1) | GSM10284559<br>(Tgfbr2loxPpos)<br>(CONTROL) | GSM10284558<br>(Foxd1Cre_Six2Cre_Tgfbr2loxPneg)<br>(MUTANT) |
| MD311219-8<br>(CONTROL2) | MD100220-9<br>(MUTANT2) |  |  |
| MD060120-2<br>(CONTROL3) | MD120220-7<br>(MUTANT3) |  |  |
| MD110220-2<br>(CONTROL4) | MD301019-4<br>(MUTANT4) |  |  |

**Supplementary Table 4.** Primary antibodies for Immunofluorescence, Western blot and Co-immunoprecipitations.

| **Antibody** | **Source** |
|---|---|
| Cadm1 (IF, WB, co-IP)<br>Anti-SynCAM (TSLC1/CADM1) (Human) mAb | MBLBIO Cat# CM005-3 |
| SIX2 (IF) | Protein Tech Cat# 11562-1-AP |
| PBX1 (IF) | Cell Signaling Cat#4342 |
| NCAM (IF) | Sigma Cat#C-9672 |
| NCAM (WB and co-IP) | R&D Systems Cat# AF2408SP |
| Phalloidin-iFluor 488 Reagent | Abcam Cat# ab176753 |
| DAPI | Sigma Cat#D9564 |

**Supplementary Table 5.**
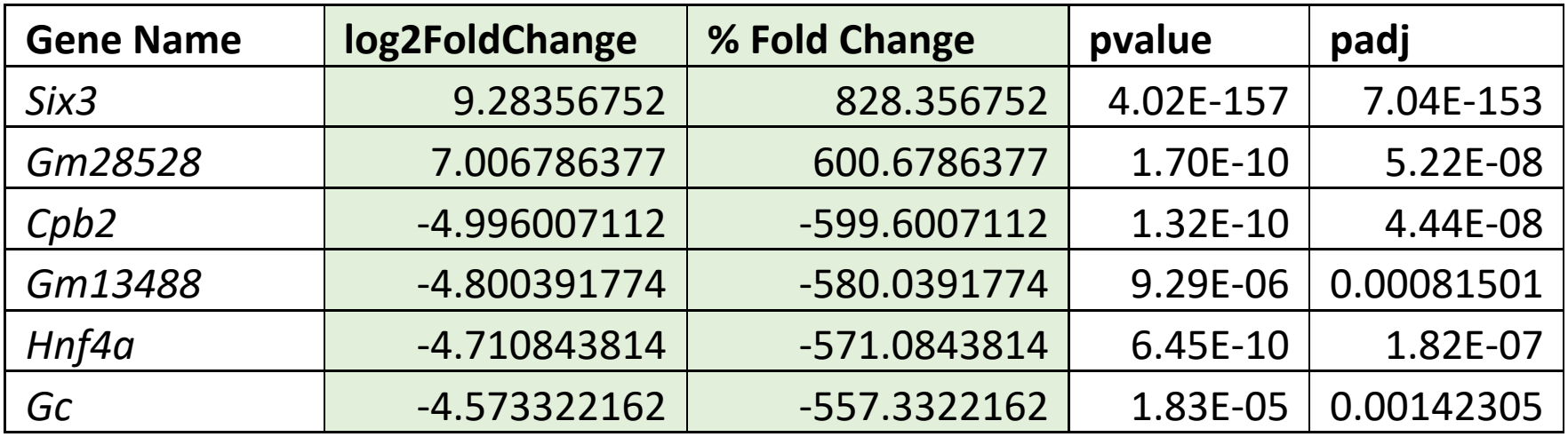
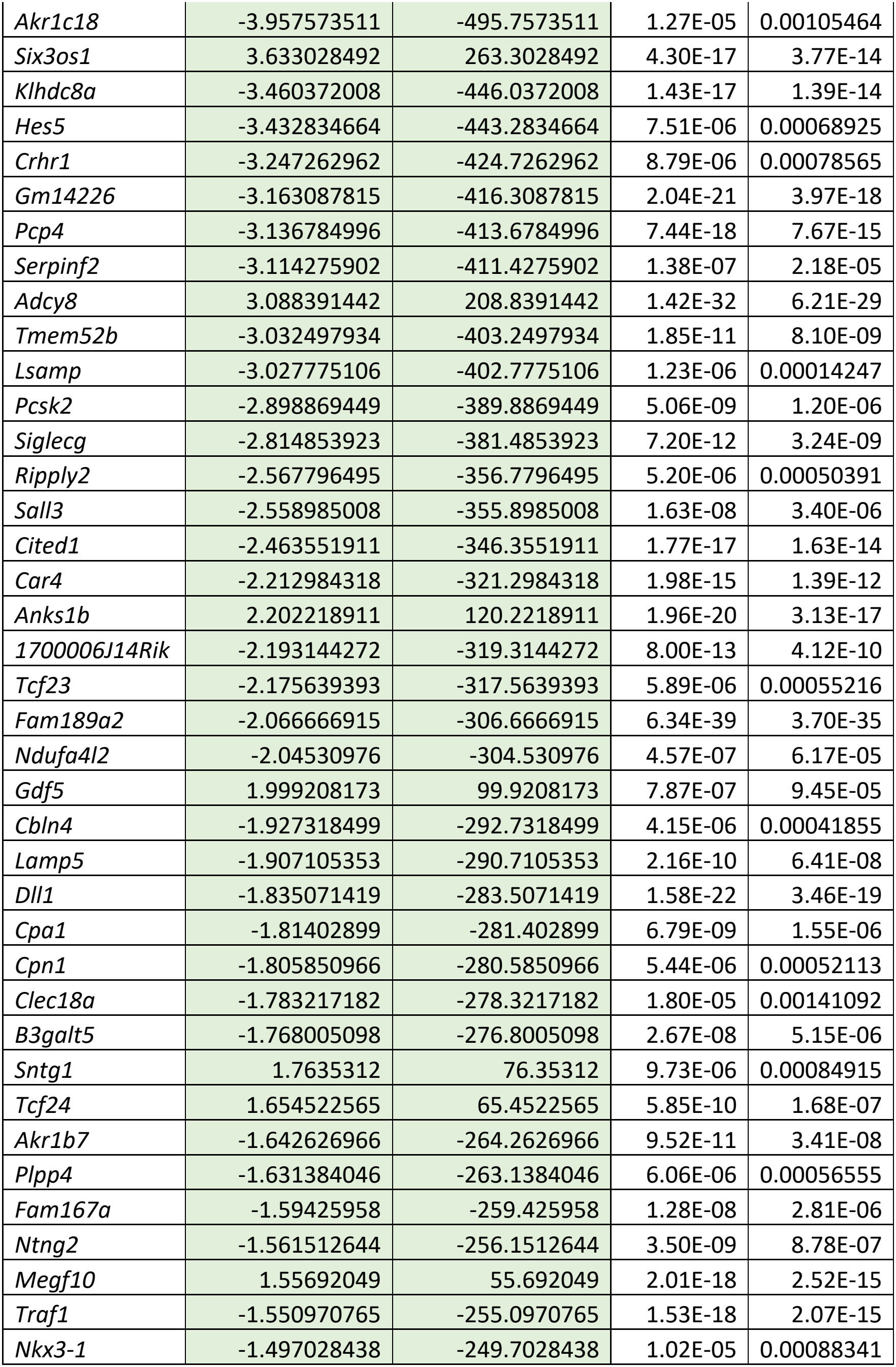
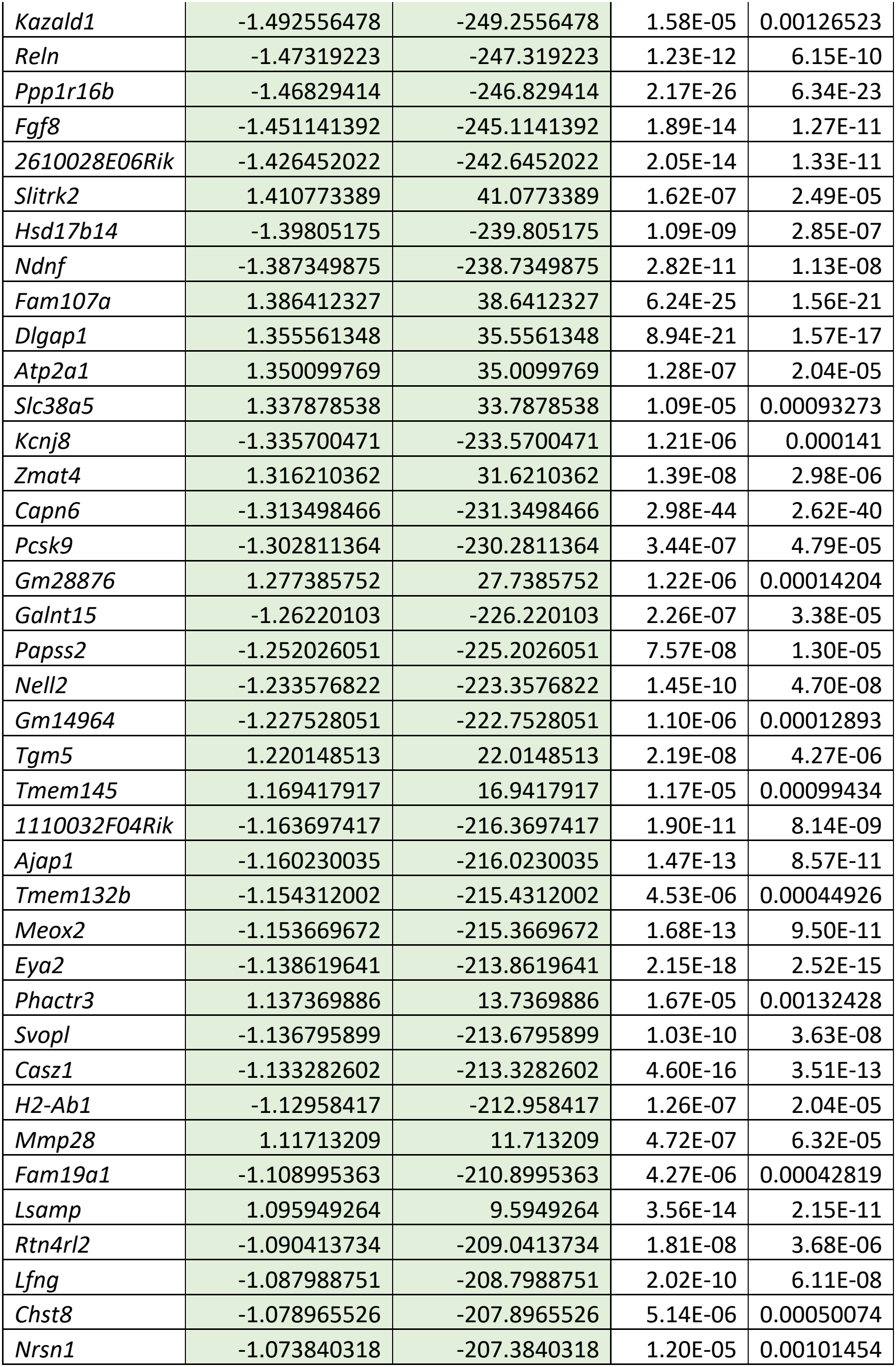
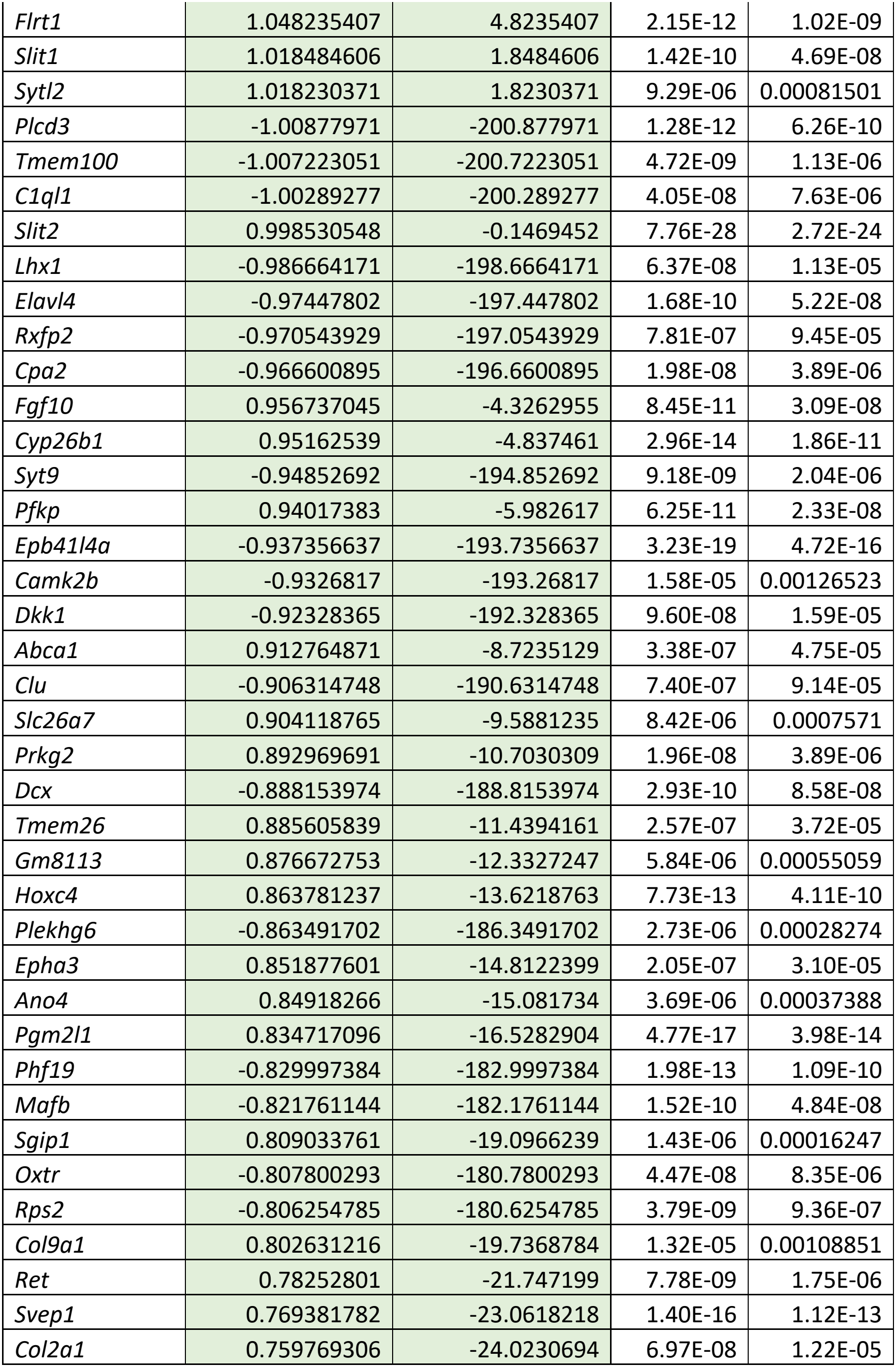
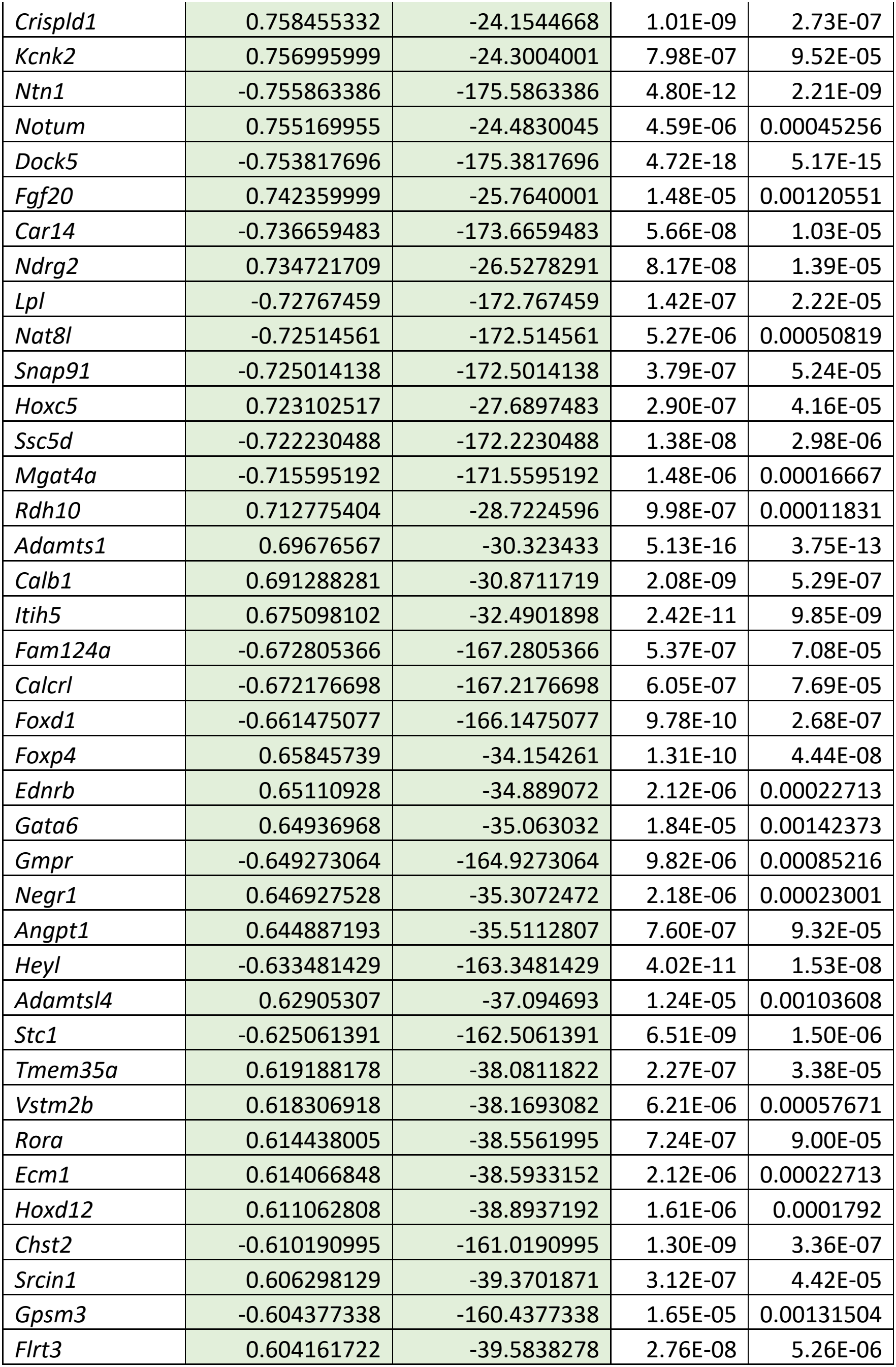
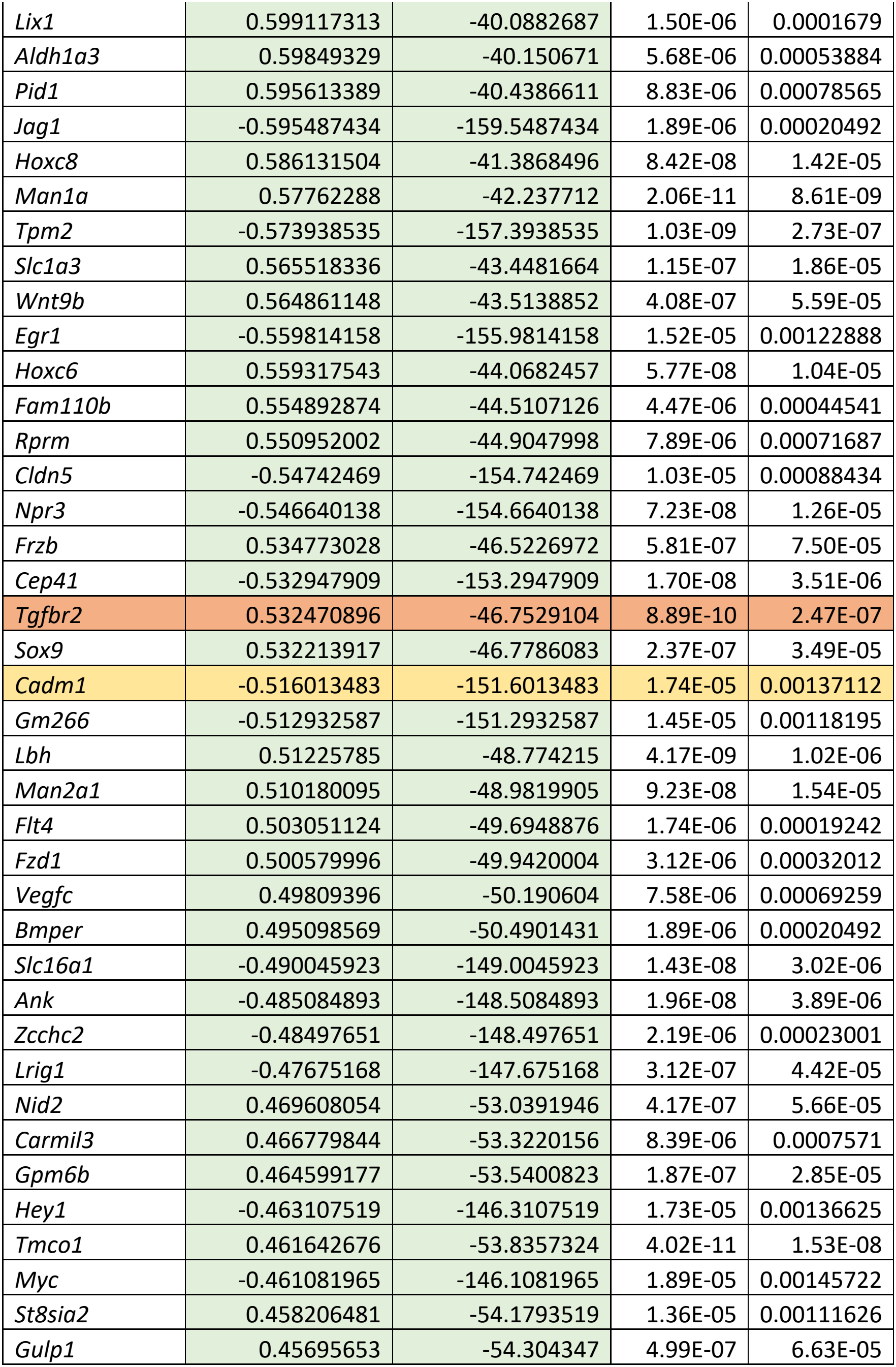
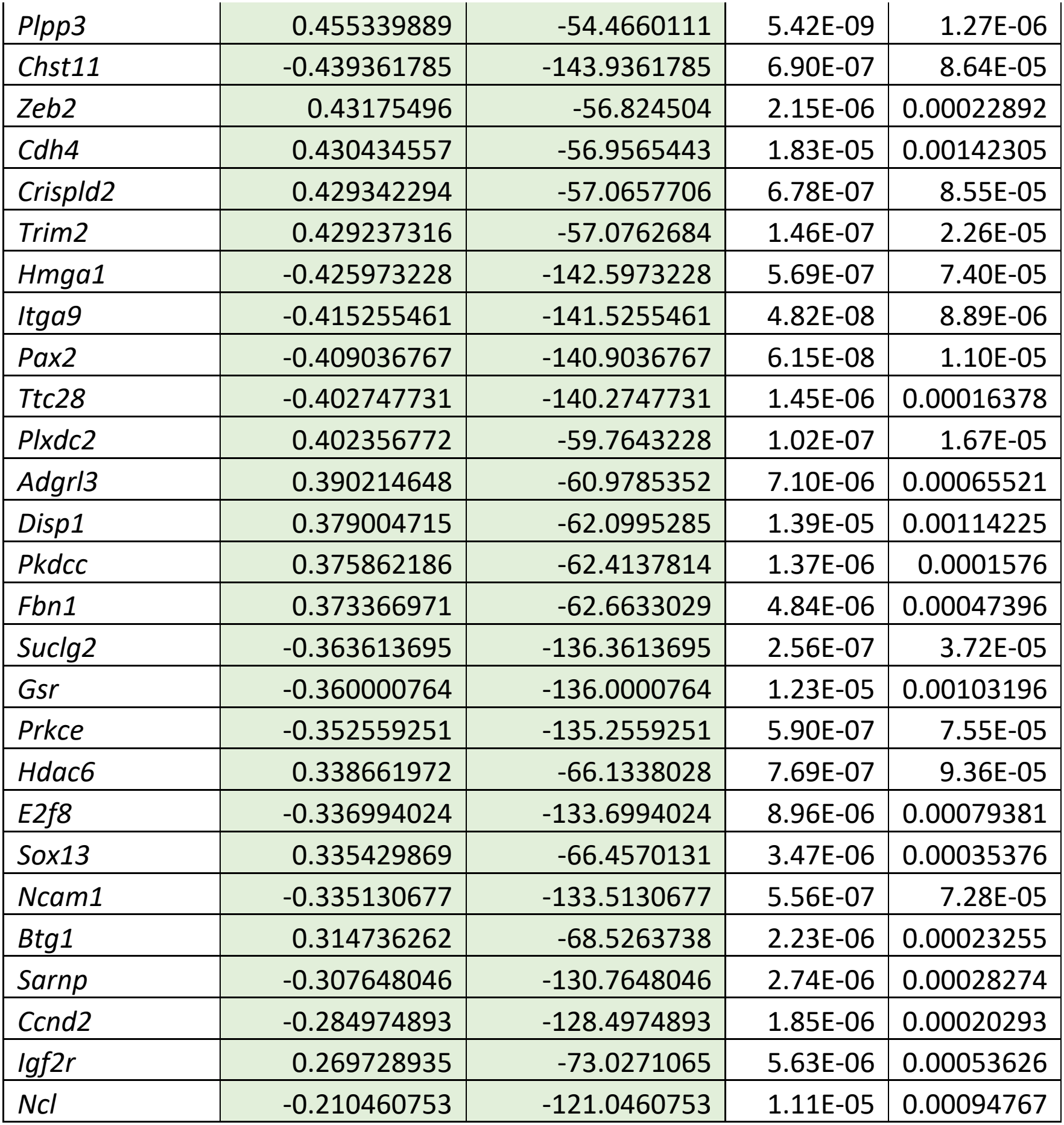
Full list of DEGs of *Foxd1Cre; Six2Cre;Tgfbr2^fl/fl^* mutant embryonic kidneys.

| **Gene Name** | **log2FoldChange** | **% Fold Change** | **pvalue** | **padj** |
|---|---|---|---|---|
| *Six3* | 9.28356752 | 828.356752 | 4.02E-157 | 7.04E-153 |
| *Gm28528* | 7.006786377 | 600.6786377 | 1.70E-10 | 5.22E-08 |
| *Cpb2* | -4.996007112 | -599.6007112 | 1.32E-10 | 4.44E-08 |
| *Gm13488* | -4.800391774 | -580.0391774 | 9.29E-06 | 0.00081501 |
| *Hnf4a* | -4.710843814 | -571.0843814 | 6.45E-10 | 1.82E-07 |
| *Gc* | -4.573322162 | -557.3322162 | 1.83E-05 | 0.00142305 |
| *Akr1c18* | -3.957573511 | -495.7573511 | 1.27E-05 | 0.00105464 |
| *Six3os1* | 3.633028492 | 263.3028492 | 4.30E-17 | 3.77E-14 |
| *Klhdc8a* | -3.460372008 | -446.0372008 | 1.43E-17 | 1.39E-14 |
| *Hes5* | -3.432834664 | -443.2834664 | 7.51E-06 | 0.00068925 |
| *Crhr1* | -3.247262962 | -424.7262962 | 8.79E-06 | 0.00078565 |
| *Gm14226* | -3.163087815 | -416.3087815 | 2.04E-21 | 3.97E-18 |
| *Pcp4* | -3.136784996 | -413.6784996 | 7.44E-18 | 7.67E-15 |
| *Serpinf2* | -3.114275902 | -411.4275902 | 1.38E-07 | 2.18E-05 |
| *Adcy8* | 3.088391442 | 208.8391442 | 1.42E-32 | 6.21E-29 |
| *Tmem52b* | -3.032497934 | -403.2497934 | 1.85E-11 | 8.10E-09 |
| *Lsamp* | -3.027775106 | -402.7775106 | 1.23E-06 | 0.00014247 |
| *Pcsk2* | -2.898869449 | -389.8869449 | 5.06E-09 | 1.20E-06 |
| *Siglecg* | -2.814853923 | -381.4853923 | 7.20E-12 | 3.24E-09 |
| *Ripply2* | -2.567796495 | -356.7796495 | 5.20E-06 | 0.00050391 |
| *Sall3* | -2.558985008 | -355.8985008 | 1.63E-08 | 3.40E-06 |
| *Cited1* | -2.463551911 | -346.3551911 | 1.77E-17 | 1.63E-14 |
| *Car4* | -2.212984318 | -321.2984318 | 1.98E-15 | 1.39E-12 |
| *Anks1b* | 2.202218911 | 120.2218911 | 1.96E-20 | 3.13E-17 |
| *1700006J14Rik* | -2.193144272 | -319.3144272 | 8.00E-13 | 4.12E-10 |
| *Tcf23* | -2.175639393 | -317.5639393 | 5.89E-06 | 0.00055216 |
| *Fam189a2* | -2.066666915 | -306.6666915 | 6.34E-39 | 3.70E-35 |
| *Ndufa4l2* | -2.04530976 | -304.530976 | 4.57E-07 | 6.17E-05 |
| *Gdf5* | 1.999208173 | 99.9208173 | 7.87E-07 | 9.45E-05 |
| *Cbln4* | -1.927318499 | -292.7318499 | 4.15E-06 | 0.00041855 |
| *Lamp5* | -1.907105353 | -290.7105353 | 2.16E-10 | 6.41E-08 |
| *Dll1* | -1.835071419 | -283.5071419 | 1.58E-22 | 3.46E-19 |
| *Cpa1* | -1.81402899 | -281.402899 | 6.79E-09 | 1.55E-06 |
| *Cpn1* | -1.805850966 | -280.5850966 | 5.44E-06 | 0.00052113 |
| *Clec18a* | -1.783217182 | -278.3217182 | 1.80E-05 | 0.00141092 |
| *B3galt5* | -1.768005098 | -276.8005098 | 2.67E-08 | 5.15E-06 |
| *Sntg1* | 1.7635312 | 76.35312 | 9.73E-06 | 0.00084915 |
| *Tcf24* | 1.654522565 | 65.4522565 | 5.85E-10 | 1.68E-07 |
| *Akr1b7* | -1.642626966 | -264.2626966 | 9.52E-11 | 3.41E-08 |
| *Plpp4* | -1.631384046 | -263.1384046 | 6.06E-06 | 0.00056555 |
| *Fam167a* | -1.59425958 | -259.425958 | 1.28E-08 | 2.81E-06 |
| *Ntng2* | -1.561512644 | -256.1512644 | 3.50E-09 | 8.78E-07 |
| *Megf10* | 1.55692049 | 55.692049 | 2.01E-18 | 2.52E-15 |
| *Traf1* | -1.550970765 | -255.0970765 | 1.53E-18 | 2.07E-15 |
| *Nkx3-1* | -1.497028438 | -249.7028438 | 1.02E-05 | 0.00088341 |
| *Kazald1* | -1.492556478 | -249.2556478 | 1.58E-05 | 0.00126523 |
| *Reln* | -1.47319223 | -247.319223 | 1.23E-12 | 6.15E-10 |
| *Ppp1r16b* | -1.46829414 | -246.829414 | 2.17E-26 | 6.34E-23 |
| *Fgf8* | -1.451141392 | -245.1141392 | 1.89E-14 | 1.27E-11 |
| *2610028E06Rik* | -1.426452022 | -242.6452022 | 2.05E-14 | 1.33E-11 |
| *Slitrk2* | 1.410773389 | 41.0773389 | 1.62E-07 | 2.49E-05 |
| *Hsd17b14* | -1.39805175 | -239.805175 | 1.09E-09 | 2.85E-07 |
| *Ndnf* | -1.387349875 | -238.7349875 | 2.82E-11 | 1.13E-08 |
| *Fam107a* | 1.386412327 | 38.6412327 | 6.24E-25 | 1.56E-21 |
| *Dlgap1* | 1.355561348 | 35.5561348 | 8.94E-21 | 1.57E-17 |
| *Atp2a1* | 1.350099769 | 35.0099769 | 1.28E-07 | 2.04E-05 |
| *Slc38a5* | 1.337878538 | 33.7878538 | 1.09E-05 | 0.00093273 |
| *Kcnj8* | -1.335700471 | -233.5700471 | 1.21E-06 | 0.000141 |
| *Zmat4* | 1.316210362 | 31.6210362 | 1.39E-08 | 2.98E-06 |
| *Capn6* | -1.313498466 | -231.3498466 | 2.98E-44 | 2.62E-40 |
| *Pcsk9* | -1.302811364 | -230.2811364 | 3.44E-07 | 4.79E-05 |
| *Gm28876* | 1.277385752 | 27.7385752 | 1.22E-06 | 0.00014204 |
| *Galnt15* | -1.26220103 | -226.220103 | 2.26E-07 | 3.38E-05 |
| *Papss2* | -1.252026051 | -225.2026051 | 7.57E-08 | 1.30E-05 |
| *Nell2* | -1.233576822 | -223.3576822 | 1.45E-10 | 4.70E-08 |
| *Gm14964* | -1.227528051 | -222.7528051 | 1.10E-06 | 0.00012893 |
| *Tgm5* | 1.220148513 | 22.0148513 | 2.19E-08 | 4.27E-06 |
| *Tmem145* | 1.169417917 | 16.9417917 | 1.17E-05 | 0.00099434 |
| *1110032F04Rik* | -1.163697417 | -216.3697417 | 1.90E-11 | 8.14E-09 |
| *Ajap1* | -1.160230035 | -216.0230035 | 1.47E-13 | 8.57E-11 |
| *Tmem132b* | -1.154312002 | -215.4312002 | 4.53E-06 | 0.00044926 |
| *Meox2* | -1.153669672 | -215.3669672 | 1.68E-13 | 9.50E-11 |
| *Eya2* | -1.138619641 | -213.8619641 | 2.15E-18 | 2.52E-15 |
| *Phactr3* | 1.137369886 | 13.7369886 | 1.67E-05 | 0.00132428 |
| *Svopl* | -1.136795899 | -213.6795899 | 1.03E-10 | 3.63E-08 |
| *Casz1* | -1.133282602 | -213.3282602 | 4.60E-16 | 3.51E-13 |
| *H2-Ab1* | -1.12958417 | -212.958417 | 1.26E-07 | 2.04E-05 |
| *Mmp28* | 1.11713209 | 11.713209 | 4.72E-07 | 6.32E-05 |
| *Fam19a1* | -1.108995363 | -210.8995363 | 4.27E-06 | 0.00042819 |
| *Lsamp* | 1.095949264 | 9.5949264 | 3.56E-14 | 2.15E-11 |
| *Rtn4rl2* | -1.090413734 | -209.0413734 | 1.81E-08 | 3.68E-06 |
| *Lfng* | -1.087988751 | -208.7988751 | 2.02E-10 | 6.11E-08 |
| *Chst8* | -1.078965526 | -207.8965526 | 5.14E-06 | 0.00050074 |
| *Nrsn1* | -1.073840318 | -207.3840318 | 1.20E-05 | 0.00101454 |
| *Flrt1* | 1.048235407 | 4.8235407 | 2.15E-12 | 1.02E-09 |
| *Slit1* | 1.018484606 | 1.8484606 | 1.42E-10 | 4.69E-08 |
| *Sytl2* | 1.018230371 | 1.8230371 | 9.29E-06 | 0.00081501 |
| *Plcd3* | -1.00877971 | -200.877971 | 1.28E-12 | 6.26E-10 |
| *Tmem100* | -1.007223051 | -200.7223051 | 4.72E-09 | 1.13E-06 |
| *C1ql1* | -1.00289277 | -200.289277 | 4.05E-08 | 7.63E-06 |
| *Slit2* | 0.998530548 | -0.1469452 | 7.76E-28 | 2.72E-24 |
| *Lhx1* | -0.986664171 | -198.6664171 | 6.37E-08 | 1.13E-05 |
| *Elavl4* | -0.97447802 | -197.447802 | 1.68E-10 | 5.22E-08 |
| *Rxfp2* | -0.970543929 | -197.0543929 | 7.81E-07 | 9.45E-05 |
| *Cpa2* | -0.966600895 | -196.6600895 | 1.98E-08 | 3.89E-06 |
| *Fgf10* | 0.956737045 | -4.3262955 | 8.45E-11 | 3.09E-08 |
| *Cyp26b1* | 0.95162539 | -4.837461 | 2.96E-14 | 1.86E-11 |
| *Syt9* | -0.94852692 | -194.852692 | 9.18E-09 | 2.04E-06 |
| *Pfkp* | 0.94017383 | -5.982617 | 6.25E-11 | 2.33E-08 |
| *Epb41l4a* | -0.937356637 | -193.7356637 | 3.23E-19 | 4.72E-16 |
| *Camk2b* | -0.9326817 | -193.26817 | 1.58E-05 | 0.00126523 |
| *Dkk1* | -0.92328365 | -192.328365 | 9.60E-08 | 1.59E-05 |
| *Abca1* | 0.912764871 | -8.7235129 | 3.38E-07 | 4.75E-05 |
| *Clu* | -0.906314748 | -190.6314748 | 7.40E-07 | 9.14E-05 |
| *Slc26a7* | 0.904118765 | -9.5881235 | 8.42E-06 | 0.0007571 |
| *Prkg2* | 0.892969691 | -10.7030309 | 1.96E-08 | 3.89E-06 |
| *Dcx* | -0.888153974 | -188.8153974 | 2.93E-10 | 8.58E-08 |
| *Tmem26* | 0.885605839 | -11.4394161 | 2.57E-07 | 3.72E-05 |
| *Gm8113* | 0.876672753 | -12.3327247 | 5.84E-06 | 0.00055059 |
| *Hoxc4* | 0.863781237 | -13.6218763 | 7.73E-13 | 4.11E-10 |
| *Plekhg6* | -0.863491702 | -186.3491702 | 2.73E-06 | 0.00028274 |
| *Epha3* | 0.851877601 | -14.8122399 | 2.05E-07 | 3.10E-05 |
| *Ano4* | 0.84918266 | -15.081734 | 3.69E-06 | 0.00037388 |
| *Pgm2l1* | 0.834717096 | -16.5282904 | 4.77E-17 | 3.98E-14 |
| *Phf19* | -0.829997384 | -182.9997384 | 1.98E-13 | 1.09E-10 |
| *Mafb* | -0.821761144 | -182.1761144 | 1.52E-10 | 4.84E-08 |
| *Sgip1* | 0.809033761 | -19.0966239 | 1.43E-06 | 0.00016247 |
| *Oxtr* | -0.807800293 | -180.7800293 | 4.47E-08 | 8.35E-06 |
| *Rps2* | -0.806254785 | -180.6254785 | 3.79E-09 | 9.36E-07 |
| *Col9a1* | 0.802631216 | -19.7368784 | 1.32E-05 | 0.00108851 |
| *Ret* | 0.78252801 | -21.747199 | 7.78E-09 | 1.75E-06 |
| *Svep1* | 0.769381782 | -23.0618218 | 1.40E-16 | 1.12E-13 |
| *Col2a1* | 0.759769306 | -24.0230694 | 6.97E-08 | 1.22E-05 |
| *Crispld1* | 0.758455332 | -24.1544668 | 1.01E-09 | 2.73E-07 |
| *Kcnk2* | 0.756995999 | -24.3004001 | 7.98E-07 | 9.52E-05 |
| *Ntn1* | -0.755863386 | -175.5863386 | 4.80E-12 | 2.21E-09 |
| *Notum* | 0.755169955 | -24.4830045 | 4.59E-06 | 0.00045256 |
| *Dock5* | -0.753817696 | -175.3817696 | 4.72E-18 | 5.17E-15 |
| *Fgf20* | 0.742359999 | -25.7640001 | 1.48E-05 | 0.00120551 |
| *Car14* | -0.736659483 | -173.6659483 | 5.66E-08 | 1.03E-05 |
| *Ndrg2* | 0.734721709 | -26.5278291 | 8.17E-08 | 1.39E-05 |
| *Lpl* | -0.72767459 | -172.767459 | 1.42E-07 | 2.22E-05 |
| *Nat8l* | -0.72514561 | -172.514561 | 5.27E-06 | 0.00050819 |
| *Snap91* | -0.725014138 | -172.5014138 | 3.79E-07 | 5.24E-05 |
| *Hoxc5* | 0.723102517 | -27.6897483 | 2.90E-07 | 4.16E-05 |
| *Ssc5d* | -0.722230488 | -172.2230488 | 1.38E-08 | 2.98E-06 |
| *Mgat4a* | -0.715595192 | -171.5595192 | 1.48E-06 | 0.00016667 |
| *Rdh10* | 0.712775404 | -28.7224596 | 9.98E-07 | 0.00011831 |
| *Adamts1* | 0.69676567 | -30.323433 | 5.13E-16 | 3.75E-13 |
| *Calb1* | 0.691288281 | -30.8711719 | 2.08E-09 | 5.29E-07 |
| *Itih5* | 0.675098102 | -32.4901898 | 2.42E-11 | 9.85E-09 |
| *Fam124a* | -0.672805366 | -167.2805366 | 5.37E-07 | 7.08E-05 |
| *Calcrl* | -0.672176698 | -167.2176698 | 6.05E-07 | 7.69E-05 |
| *Foxd1* | -0.661475077 | -166.1475077 | 9.78E-10 | 2.68E-07 |
| *Foxp4* | 0.65845739 | -34.154261 | 1.31E-10 | 4.44E-08 |
| *Ednrb* | 0.65110928 | -34.889072 | 2.12E-06 | 0.00022713 |
| *Gata6* | 0.64936968 | -35.063032 | 1.84E-05 | 0.00142373 |
| *Gmpr* | -0.649273064 | -164.9273064 | 9.82E-06 | 0.00085216 |
| *Negr1* | 0.646927528 | -35.3072472 | 2.18E-06 | 0.00023001 |
| *Angpt1* | 0.644887193 | -35.5112807 | 7.60E-07 | 9.32E-05 |
| *Heyl* | -0.633481429 | -163.3481429 | 4.02E-11 | 1.53E-08 |
| *Adamtsl4* | 0.62905307 | -37.094693 | 1.24E-05 | 0.00103608 |
| *Stc1* | -0.625061391 | -162.5061391 | 6.51E-09 | 1.50E-06 |
| *Tmem35a* | 0.619188178 | -38.0811822 | 2.27E-07 | 3.38E-05 |
| *Vstm2b* | 0.618306918 | -38.1693082 | 6.21E-06 | 0.00057671 |
| *Rora* | 0.614438005 | -38.5561995 | 7.24E-07 | 9.00E-05 |
| *Ecm1* | 0.614066848 | -38.5933152 | 2.12E-06 | 0.00022713 |
| *Hoxd12* | 0.611062808 | -38.8937192 | 1.61E-06 | 0.0001792 |
| *Chst2* | -0.610190995 | -161.0190995 | 1.30E-09 | 3.36E-07 |
| *Srcin1* | 0.606298129 | -39.3701871 | 3.12E-07 | 4.42E-05 |
| *Gpsm3* | -0.604377338 | -160.4377338 | 1.65E-05 | 0.00131504 |
| *Flrt3* | 0.604161722 | -39.5838278 | 2.76E-08 | 5.26E-06 |
| *Lix1* | 0.599117313 | -40.0882687 | 1.50E-06 | 0.0001679 |
| *Aldh1a3* | 0.59849329 | -40.150671 | 5.68E-06 | 0.00053884 |
| *Pid1* | 0.595613389 | -40.4386611 | 8.83E-06 | 0.00078565 |
| *Jag1* | -0.595487434 | -159.5487434 | 1.89E-06 | 0.00020492 |
| *Hoxc8* | 0.586131504 | -41.3868496 | 8.42E-08 | 1.42E-05 |
| *Man1a* | 0.57762288 | -42.237712 | 2.06E-11 | 8.61E-09 |
| *Tpm2* | -0.573938535 | -157.3938535 | 1.03E-09 | 2.73E-07 |
| *Slc1a3* | 0.565518336 | -43.4481664 | 1.15E-07 | 1.86E-05 |
| *Wnt9b* | 0.564861148 | -43.5138852 | 4.08E-07 | 5.59E-05 |
| *Egr1* | -0.559814158 | -155.9814158 | 1.52E-05 | 0.00122888 |
| *Hoxc6* | 0.559317543 | -44.0682457 | 5.77E-08 | 1.04E-05 |
| *Fam110b* | 0.554892874 | -44.5107126 | 4.47E-06 | 0.00044541 |
| *Rprm* | 0.550952002 | -44.9047998 | 7.89E-06 | 0.00071687 |
| *Cldn5* | -0.54742469 | -154.742469 | 1.03E-05 | 0.00088434 |
| *Npr3* | -0.546640138 | -154.6640138 | 7.23E-08 | 1.26E-05 |
| *Frzb* | 0.534773028 | -46.5226972 | 5.81E-07 | 7.50E-05 |
| *Cep41* | -0.532947909 | -153.2947909 | 1.70E-08 | 3.51E-06 |
| *Tgfbr2* | 0.532470896 | -46.7529104 | 8.89E-10 | 2.47E-07 |
| *Sox9* | 0.532213917 | -46.7786083 | 2.37E-07 | 3.49E-05 |
| *Cadm1* | -0.516013483 | -151.6013483 | 1.74E-05 | 0.00137112 |
| *Gm266* | -0.512932587 | -151.2932587 | 1.45E-05 | 0.00118195 |
| *Lbh* | 0.51225785 | -48.774215 | 4.17E-09 | 1.02E-06 |
| *Man2a1* | 0.510180095 | -48.9819905 | 9.23E-08 | 1.54E-05 |
| *Flt4* | 0.503051124 | -49.6948876 | 1.74E-06 | 0.00019242 |
| *Fzd1* | 0.500579996 | -49.9420004 | 3.12E-06 | 0.00032012 |
| *Vegfc* | 0.49809396 | -50.190604 | 7.58E-06 | 0.00069259 |
| *Bmper* | 0.495098569 | -50.4901431 | 1.89E-06 | 0.00020492 |
| *Slc16a1* | -0.490045923 | -149.0045923 | 1.43E-08 | 3.02E-06 |
| *Ank* | -0.485084893 | -148.5084893 | 1.96E-08 | 3.89E-06 |
| *Zcchc2* | -0.48497651 | -148.497651 | 2.19E-06 | 0.00023001 |
| *Lrig1* | -0.47675168 | -147.675168 | 3.12E-07 | 4.42E-05 |
| *Nid2* | 0.469608054 | -53.0391946 | 4.17E-07 | 5.66E-05 |
| *Carmil3* | 0.466779844 | -53.3220156 | 8.39E-06 | 0.0007571 |
| *Gpm6b* | 0.464599177 | -53.5400823 | 1.87E-07 | 2.85E-05 |
| *Hey1* | -0.463107519 | -146.3107519 | 1.73E-05 | 0.00136625 |
| *Tmco1* | 0.461642676 | -53.8357324 | 4.02E-11 | 1.53E-08 |
| *Myc* | -0.461081965 | -146.1081965 | 1.89E-05 | 0.00145722 |
| *St8sia2* | 0.458206481 | -54.1793519 | 1.36E-05 | 0.00111626 |
| *Gulp1* | 0.45695653 | -54.304347 | 4.99E-07 | 6.63E-05 |
| *Plpp3* | 0.455339889 | -54.4660111 | 5.42E-09 | 1.27E-06 |
| *Chst11* | -0.439361785 | -143.9361785 | 6.90E-07 | 8.64E-05 |
| *Zeb2* | 0.43175496 | -56.824504 | 2.15E-06 | 0.00022892 |
| *Cdh4* | 0.430434557 | -56.9565443 | 1.83E-05 | 0.00142305 |
| *Crispld2* | 0.429342294 | -57.0657706 | 6.78E-07 | 8.55E-05 |
| *Trim2* | 0.429237316 | -57.0762684 | 1.46E-07 | 2.26E-05 |
| *Hmga1* | -0.425973228 | -142.5973228 | 5.69E-07 | 7.40E-05 |
| *Itga9* | -0.415255461 | -141.5255461 | 4.82E-08 | 8.89E-06 |
| *Pax2* | -0.409036767 | -140.9036767 | 6.15E-08 | 1.10E-05 |
| *Ttc28* | -0.402747731 | -140.2747731 | 1.45E-06 | 0.00016378 |
| *Plxdc2* | 0.402356772 | -59.7643228 | 1.02E-07 | 1.67E-05 |
| *Adgrl3* | 0.390214648 | -60.9785352 | 7.10E-06 | 0.00065521 |
| *Disp1* | 0.379004715 | -62.0995285 | 1.39E-05 | 0.00114225 |
| *Pkdcc* | 0.375862186 | -62.4137814 | 1.37E-06 | 0.0001576 |
| *Fbn1* | 0.373366971 | -62.6633029 | 4.84E-06 | 0.00047396 |
| *Suclg2* | -0.363613695 | -136.3613695 | 2.56E-07 | 3.72E-05 |
| *Gsr* | -0.360000764 | -136.0000764 | 1.23E-05 | 0.00103196 |
| *Prkce* | -0.352559251 | -135.2559251 | 5.90E-07 | 7.55E-05 |
| *Hdac6* | 0.338661972 | -66.1338028 | 7.69E-07 | 9.36E-05 |
| *E2f8* | -0.336994024 | -133.6994024 | 8.96E-06 | 0.00079381 |
| *Sox13* | 0.335429869 | -66.4570131 | 3.47E-06 | 0.00035376 |
| *Ncam1* | -0.335130677 | -133.5130677 | 5.56E-07 | 7.28E-05 |
| *Btg1* | 0.314736262 | -68.5263738 | 2.23E-06 | 0.00023255 |
| *Sarnp* | -0.307648046 | -130.7648046 | 2.74E-06 | 0.00028274 |
| *Ccnd2* | -0.284974893 | -128.4974893 | 1.85E-06 | 0.00020293 |
| *Igf2r* | 0.269728935 | -73.0271065 | 5.63E-06 | 0.00053626 |
| *Ncl* | -0.210460753 | -121.0460753 | 1.11E-05 | 0.00094767 |

## Notes

### Competing Interest Statement

The authors have declared no competing interest.

## References

Abbate, M., Brown, D., & Bonventre, J. V. (1999). Expression of NCAM recapitulates tubulogenic development in kidneys recovering from acute ischemia. American Journal of Physiology-Renal Physiology, 277(3), F454–F463. doi:10.1152/ajprenal.1999.277.3.F454

Abbate, M., Brown, D., & Bonventre, J. V. (1999). Expression of NCAM recapitulates tubulogenic development in kidneys recovering from acute ischemia. Am J Physiol, 277(3), F454–463. doi:10.1152/ajprenal.1999.277.3.F454

Andl, C. D., Fargnoli, B. B., Okawa, T., Bowser, M., Takaoka, M., Nakagawa, H.,…Rustgi, A. K. (2006). Coordinated functions of E-cadherin and transforming growth factor beta receptor II in vitro and in vivo. Cancer Research, 66(20), 9878–9885. doi:10.1158/0008-5472.CAN-05-4157

Bertram, J. F., Soosaipillai, M. C., Ricardo, S. D., & Ryan, G. B. (1992). Total numbers of glomeruli and individual glomerular cell types in the normal rat kidney. Cell Tissue Res, 270(1), 37–45. doi:10.1007/bf00381877

BlastP. (2026). Protein blast: Align two or more sequences using blast. Retrieved from https://blast.ncbi.nlm.nih.gov/Blast.cgi?PAGE=Proteins&PROGRAM=blastp&BLAST_PROGRAMS=blastp&PAGE_TYPE=BlastSearch&BLAST_SPEC=blast2seq

Cain, J. E., Islam, E., Haxho, F., Chen, L., Bridgewater, D., Nieuwenhuis, E.,…Rosenblum, N. D. (2009). GLI3 repressor controls nephron number via regulation of Wnt11 and Ret in ureteric tip cells. PLoS One, 4(10), e7313. doi:10.1371/journal.pone.0007313

Carroll, T. J., & Das, A. (2011). Planar cell polarity in kidney development and disease. Organogenesis, 7(3), 180–190. doi:10.4161/org.7.3.18320

Charlton, J. R., Baldelomar, E. J., Hyatt, D. M., & Bennett, K. M. (2021). Nephron number and its determinants: a 2020 update. Pediatr Nephrol, 36(4), 797–807. doi:10.1007/s00467-020-04534-2

Chevalier, R. L. (2023). CAKUT: A Pediatric and Evolutionary Perspective on the Leading Cause of CKD in Childhood. Pediatr Rep, 15(1), 143–153. doi:10.3390/pediatric15010012

Colombo, F., & Meldolesi, J. (2015). L1-CAM and N-CAM: From Adhesion Proteins to Pharmacological Targets. Trends Pharmacol Sci, 36(11), 769–781. doi:10.1016/j.tips.2015.08.004

Costantini, F., & Kopan, R. (2010). Patterning a complex organ: branching morphogenesis and nephron segmentation in kidney development. Dev Cell, 18(5), 698–712. doi:10.1016/j.devcel.2010.04.008

Dahl, U., Sjödin, A., Larue, L., Radice, G. L., Cajander, S., Takeichi, M.,…Semb, H. (2002). Genetic dissection of cadherin function during nephrogenesis. Mol Cell Biol, 22(5), 1474–1487. doi:10.1128/mcb.22.5.1474-1487.2002

Der, B., Bugacov, H., Briantseva, B. M., & McMahon, A. P. (2024). Cadherin adhesion complexes direct cell aggregation in the epithelial transition of Wnt-induced nephron progenitor cells. Development, 151(18). doi:10.1242/dev.202303

Gallegos, T. F., Martovetsky, G., Kouznetsova, V. L., Bush, K. T., & Nigám, S. K. (2012). Organic Anion and Cation SLC22 “Drug” Transporter (Oat1, Oat3, and Oct1) Regulation During Development and Maturation of the Kidney Proximal Tubule. PLoS One, 7(7), e40796. doi:10.1371/journal.pone.0040796

Hane, M., Kitajima, K., & Sato, C. (2022). Comprehensive Analysis of Oligo/Polysialylglycoconjugates in Cancer Cell Lines. Int J Mol Sci, 23(10). doi:10.3390/ijms23105569

Hendry, C., Rumballe, B., Moritz, K., & Little, M. H. (2011). Defining and redefining the nephron progenitor population. Pediatr Nephrol, 26(9), 1395–1406. doi:10.1007/s00467-010-1750-4

Hildebrandt, F. (2010). Genetic kidney diseases. Lancet, 375(9722), 1287–1295. doi:10.1016/s0140-6736(10)60236-x

Hohenstein, P., Pritchard-Jones, K., & Charlton, J. (2015). The Yin and Yang of Kidney Development and Wilms’ Tumors. Genes & Development, 29(5), 467–482. doi:10.1101/gad.256396.114

Horstkorte, R., & Fuss, B. (2012). Chapter 9 - Cell Adhesion Molecules. In S. T. Brady, G. J. Siegel, R. W. Albers, & D. L. Price (Eds.), Basic Neurochemistry (Eighth Edition) (pp. 165–179). New York: Academic Press.

Kapur, P., & Rakheja, D. (2011). Immunohistochemical expression of neural cell adhesion molecule in Wilms tumors, nephrogenic rests, and fetal and postnatal renal cortices. Pediatr Dev Pathol, 14(1), 16–19. doi:10.2350/10-02-0796-oa.1

Kerrigan, J. J., McGill, J. T., Davies, J. A., Andrews, L., & Sandy, J. R. (1998). The role of cell adhesion molecules in craniofacial development. J R Coll Surg Edinb, 43(4), 223–229.

Khoshdel Rad, N., Aghdami, N., & Moghadasali, R. (2020). Cellular and Molecular Mechanisms of Kidney Development: From the Embryo to the Kidney Organoid. Frontiers in Cell and Developmental Biology*, Volume 8 -* 2020. Retrieved from https://www.frontiersin.org/journals/cell-and-developmental-biology/articles/10.3389/fcell.2020.00183

Klein, G., Langegger, M., Goridis, C., & Ekblom, P. (1988). Neural cell adhesion molecules during embryonic induction and development of the kidney. Development, 102(4), 749–761. doi:10.1242/dev.102.4.749

Kohl, S., Habbig, S., Weber, L. T., & Liebau, M. C. (2021). Molecular causes of congenital anomalies of the kidney and urinary tract (CAKUT). Mol Cell Pediatr, 8(1), 2. doi:10.1186/s40348-021-00112-0

Kolvenbach, C. M., Shril, S., & Hildebrandt, F. (2023). The genetics and pathogenesis of CAKUT. Nat Rev Nephrol, 19(11), 709–720. doi:10.1038/s41581-023-00742-9

Krause, M., Rak-Raszewska, A., Pietilä, I., Quaggin, S. E., & Vainio, S. (2015). Signaling during Kidney Development. Cells, 4(2), 112–132. doi:10.3390/cells4020112

Le Bras, G. F., Taubenslag, K. J., & Andl, C. D. (2012). The regulation of cell-cell adhesion during epithelial-mesenchymal transition, motility and tumor progression. Cell Adh Migr, 6(4), 365–373. doi:10.4161/cam.21326

Little, M. H., & McMahon, A. P. (2012). Mammalian kidney development: principles, progress, and projections. Cold Spring Harb Perspect Biol, 4(5). doi:10.1101/cshperspect.a008300

Murakami, Y., Kasai, Y., Masuda, T., Ichihara, H., & Ito, T. (2025). Multiple Functions of Cell Adhesion Molecule 1 (CADM1) and Its Role in the Pathogenesis of Cancer and Other Diseases. J Nippon Med Sch, 92(2), 122–131. doi:10.1272/jnms.JNMS.2025_92-205

Murugapoopathy, V., & Gupta, I. R. (2020). A Primer on Congenital Anomalies of the Kidneys and Urinary Tracts (CAKUT). Clin J Am Soc Nephrol, 15(5), 723–731. doi:10.2215/cjn.12581019

Newman, D. K., Fu, G., Adams, T., Cui, W., Arumugam, V., Bluemn, T., & Riese, M. J. (2016). The adhesion molecule PECAM-1 enhances the TGF-β-mediated inhibition of T cell function. Science Signaling, 9(418), ra27. doi:10.1126/scisignal.aad1242

Nicolaou, N., Renkema, K. Y., Bongers, E. M., Giles, R. H., & Knoers, N. V. (2015). Genetic, environmental, and epigenetic factors involved in CAKUT. Nat Rev Nephrol, 11(12), 720–731. doi:10.1038/nrneph.2015.140

Niculovic, K. M., Vicente, M. M., Wittek, V., Kats, E., Albers, I., Flächsig-Schulz, K.,…Münster-Kühnel, A. K. (2025). Polysialic acid regulates glomerular microvasculature formation by interaction with VEGF-A188 in mice. Angiogenesis, 28(3), 31. doi:10.1007/s10456-025-09984-6

O’Brien, L. L., & McMahon, A. P. (2014). Induction and patterning of the metanephric nephron. Semin Cell Dev Biol, 36, 31–38. doi:10.1016/j.semcdb.2014.08.014

Oxburgh, L. (2018). Kidney Nephron Determination. Annu Rev Cell Dev Biol, 34, 427–450. doi:10.1146/annurev-cellbio-100616-060647

Page, J. M., Merkel, A. R., Ruppender, N. S., Guo, R., Dadwal, U. C., Cannonier, S.,…Sterling, J. A. (2015). Matrix rigidity regulates the transition of tumor cells to a bone-destructive phenotype through integrin β3 and TGF-β receptor type II. Biomaterials, 64, 33–44. doi:10.1016/j.biomaterials.2015.06.026

Perl, A. J., Liu, H., Hass, M., Adhikari, N., Chaturvedi, P., Hu, Y. C.,…Kopan, R. (2024). Reduced Nephron Endowment in Six2-TGCtg Mice Is Due to Six3 Misexpression by Aberrant Enhancer-Promoter Interactions in the Transgene. J Am Soc Nephrol, 35(5), 566–577. doi:10.1681/asn.0000000000000324

Rivero, O., Alhama-Riba, J., Ku, H. P., Fischer, M., Ortega, G., Álmos, P.,…Lesch, K. P. (2021). Haploinsufficiency of the Attention-Deficit/Hyperactivity Disorder Risk Gene St3gal3 in Mice Causes Alterations in Cognition and Expression of Genes Involved in Myelination and Sialylation. Front Genet, 12, 688488. doi:10.3389/fgene.2021.688488

Rowan, C. J., Li, W., Martirosyan, H., Erwood, S., Hu, D., Kim, Y. K.,…Rosenblum, N. D. (2018). Hedgehog-GLI signaling in Foxd1-positive stromal cells promotes murine nephrogenesis via TGFβ signaling. Development, 145(13). doi:10.1242/dev.159947

Rys, J. P., DuFort, C. C., Monteiro, D. A., Baird, M. A., Oses-Prieto, J. A., Chand, S.,…Alliston, T. N. (2015). Discrete spatial organization of TGFβ receptors couples receptor multimerization and signaling to cellular tension. eLife, 4, e09300. doi:10.7554/eLife.09300

Smart, J. A., Oleksak, J. E., & Hartsough, E. J. (2021). Cell Adhesion Molecules in Plasticity and Metastasis. Molecular Cancer Research, 19(1), 25–37. doi:10.1158/1541-7786.mcr-20-0595

Vidal, V. P., Jian-Motamedi, F., Rekima, S., Gregoire, E. P., Szenker-Ravi, E., Leushacke, M.,…Schedl, A. (2020). R-spondin signalling is essential for the maintenance and differentiation of mouse nephron progenitors. Elife, 9. doi:10.7554/eLife.53895

Vivante, A., & Hildebrandt, F. (2016). Exploring the genetic basis of early-onset chronic kidney disease. Nat Rev Nephrol, 12(3), 133–146. doi:10.1038/nrneph.2015.205

